# Interferon-λ exerts antiviral and immunomodulatory activities against *in vitro* and *in vivo* respiratory syncytial virus infection

**DOI:** 10.64898/2026.12.26.776876

**Authors:** Runqi Lin, Wilfred Gitau, Julia A. Cerato, Mauricio Muñoz, Yuliia Fedorova, Fatemeh Sedaghat, Jing Ouyang, Robin Nelson, Deanna M. Santer, Barbara N. Porto

## Abstract

Respiratory syncytial virus (RSV) is the most common cause of infant hospitalization, accounting for over 2% of all deaths of children under 5 years old. In addition, RSV infection has been linked to persistent lung disease in the form of recurrent wheeze and asthma. Currently approved RSV prophylaxis for infants includes monoclonal antibodies that have a high cost, which often limits their availability to high-income countries. Type III interferons (IFN-λs) have emerged as potential host-derived antivirals against mucosal viral infections, including SARS-CoV-2 and influenza virus. However, whether IFN-λ3 treatment is effective against RSV infection remains unknown. Here, we demonstrated that exogenous IFN-λ3 induced a strong and sustained expression of interferon-stimulated genes in human immortalized bronchial epithelial cells and that prophylactic IFN-λ3 treatment impaired RSV infection and replication in these cells. IFN-λ3 also strongly signaled in human monocyte-derived macrophages to inhibit RSV infection, with an accompanying decrease in pro-inflammatory cytokine production. Intranasal delivery of IFN-λ3 selectively upregulated ISG15 expression in mouse airway epithelium, without inducing inflammation, unlike IFN-α2 treatment where the inflammation score increased. Intranasal administration of IFN-λ3 24h before infection potently decreased infectious RSV viral load, lung pathology and inflammation, including significantly suppressing neutrophil recruitment. Moreover, prophylactic IFN-λ3 sharply diminished inflammatory cytokine expression the lung tissue of RSV-infected mice. Therapeutic IFN-λ3, given 24h after infection, also decreased infectious RSV viral load, but some immunomodulatory effects were less pronounced compared to the prophylactic treatment. Together, our findings highlight the therapeutic potential of intranasal IFN-λ as a promising strategy to prevent and treat RSV infection, combining potent antiviral activity with attenuation of virus-induced lung inflammation.

**Author Summary:** Respiratory syncytial virus (RSV) is the leading cause of hospitalization of infants and young children. Current RSV prophylaxis are usually limited to high income countries due to their high cost. Additionally, there is currently no antiviral treatment for RSV infection. Therefore, identifying novel therapeutic strategies to prevent and/or treat RSV infection is crucial. Interferon lambdas (IFN-λs) are host-derived antiviral cytokines that protect mucosal barriers, such as the lungs, against viral infection. In this study, we investigated the antiviral and immunomodulatory effects of IFN-λ3 against *in vitro* and *in vivo* RSV infection. We found that IFN-λ3 induced sustained interferon-stimulated gene (ISG) expression in human bronchial epithelial cells, inhibiting RSV infection and replication. It similarly suppressed RSV infection and downregulated pro-inflammatory cytokine production in human monocyte-derived macrophages. In a mouse model, intranasal IFN-λ3 administered 24h pre-infection markedly reduced RSV infectious titers, attenuated lung pathology, suppressed neutrophil recruitment and decreased pulmonary pro-inflammatory cytokine expression. IFN-λ3 administered 24h post-infection significantly decreased infectious viral loads, though its immunomodulatory effects were less pronounced than those observed with prophylactic treatment. Our study provides evidence that intranasal IFN-λ3 represents a promising strategy for RSV infection treatment, effectively promoting antiviral defense and protecting from virus-induced lung inflammation.

## Introduction

Respiratory syncytial virus (RSV) is a single-stranded, negative-sense RNA virus belonging to the *Pneumoviridae* family(1). RSV causes considerable illness in older adults and affects almost all children by the age of two(2). Severe RSV infection can lead to acute lower respiratory tract illnesses such as viral bronchiolitis, pneumonia and acute respiratory distress syndrome(3). Globally, RSV is the most common viral cause of lower respiratory tract infection-associated mortality and accounts for estimated 2% of all deaths of children under the age of 5(4,5). There are currently three FDA-approved RSV vaccines aimed at protecting the elderly against severe disease and a maternal vaccine to prevent severe disease in babies from birth through 6 months of age(6–9). However, this vaccine should be administered between 32-36 weeks of gestation and thus may not protect preterm infants, in whom RSV morbidity is significant. Approved RSV prophylaxis for infants includes the monoclonal antibodies palivizumab and nirsevimab, with the latter providing long-lasting, single-dose protection for RSV season(10–12). Although these monoclonal antibodies are very effective at preventing severe disease, their high cost often limits their availability to only high-income countries. Ribavirin remains the only FDA-approved antiviral against RSV infection, but the use of ribavirin is no longer recommended for routine treatments against RSV infection by the American Academy of Pediatrics due to its questionable clinical efficacy and associated adverse effects(13,14). Therefore, there is a clear need for the development of novel antiviral approaches against RSV infection for children above 6 months of age.

Severe RSV disease involves dysregulated macrophage responses and excessive release of pro-inflammatory cytokines and chemokines in the airways(15,16). Several studies suggest that macrophages are far from passive bystander cells, as they actively respond to RSV and can also be infected. We previously showed that RSV replication in macrophages leads to exaggerated pro-inflammatory cytokine release and ultimately, inflammatory cell death(17,18), which can worsen disease outcomes.

Interferons (IFNs) are a family of cytokines produced upon virus detection that play crucial roles in direct antiviral responses, inflammation regulation, and modulation of the host immune response(19). In humans, IFNs are categorized into 3 major classes (type I, type II, and type III) based on their distinct cell-surface receptors. Type I and type III IFNs induce potent direct antiviral responses through the induction of hundreds of interferon-stimulated genes (ISG), which are a diverse group of genes that encode important effector proteins in mediating antiviral and inflammatory responses(20). Type III IFNs (or IFN-λs) have been gaining increasing attention as potential host-derived therapeutics against viral infections, including respiratory viruses such as influenza and SARS-CoV-2(21–28). Both type I and type III IFNs share similar signaling mechanisms following receptor recognition(29,30), although one key difference is that type I IFNs induce interferon regulatory factor-1 (IRF-1) expression, leading to greater inflammatory potential(31). Type I IFN treatment induced a robust expression of inflammatory chemokines (*CXCL9, CXCL10, CXCL11*) downstream of IRF-1, which was not observed following type III IFN treatment(31). Kinetically, type I IFNs induce a strong and acute expression of ISGs, while type III IFN induces a weaker but sustained ISG expression(31). Another major difference is that type I IFN receptors (IFNARs) are ubiquitously expressed, whereas the high-affinity type III IFN receptor subunit IFNλR1 is primarily located on mucosal epithelial cells and a limited subset of immune cells(32–36). This difference is another factor likely contributing to the lower side effects seen when IFN-λ has been administered *in vivo* for hepatitis B or C virus infection, or more recently in acute COVID-19(21,22,26,37,38). *In vivo* animal studies using ifnlr-KO mouse models also confirmed that type III IFN plays a predominant antiviral role in mucosal viral infections compared to type I IFN(27,39,40), with type III IFNs detected earliest after an influenza infection as a first line of defense(28,41).

Here, we investigated the effects of exogenous IFN-λ3 as a potential antiviral treatment against *in vitro* and *in vivo* RSV infection. We found that prophylactic treatment with IFN-λ3 potently protected human airway epithelial cells and monocyte-derived macrophages from RSV infection by impairing RSV infection and replication, with a significant decrease in pro-inflammatory cytokines produced by macrophages. In a mouse model of RSV infection, intranasal delivery of IFN-λ3 potently reduced infectious RSV viral loads in the lung, and protected mice from RSV-induced lung immunopathology by impairing neutrophil infiltration and decreasing inflammatory cytokine expression. These results demonstrate that IFN-λ3 exerts a dual protective effect by suppressing RSV replication both *in vitro* and *in vivo* while dampening lung inflammation and tissue damage, providing evidence for its therapeutic potential against RSV infection in babies and young children.

## Results

### IFN-λ receptor and ISG expression in human airway epithelial cells during RSV infection

To determine the effects of RSV infection on IFN-λ signaling and response in immortalized, non-tumorigenic human bronchial epithelial cells, HBEC3-KT cells were infected with RSV for 48 hours. We observed that RSV infection induced IFN-λ3 secretion from HBEC3-KT cells compared to mock-infected cells (**Figure 1A**). RSV also promoted an increase in transcript levels of both *IFNLR1* and *IL10RB* at 48 hours post-infection in human bronchial epithelial cells (**Figure 1B,C**). Likewise, RSV induced a significant upregulation in *IFNLR1* and *IL10RB* mRNA levels after 48 hours of infection in alveolar epithelial A549 cells (**Supplementary Figure 1A,B**). These data demonstrate that RSV infection results in increased IFN-λ3 secretion and IFN-λ receptor expression in human bronchial and alveolar epithelial cells, suggesting the potential of using IFN-λ3 as a host-directed antiviral against RSV infection. We next sought to evaluate the antiviral potential of IFN-λ3 by measuring the kinetics of ISG expression following exogenous IFN-λ3 treatment in the absence of infection. HBEC3-KT cells were treated with recombinant human IFN-λ3 for different timepoints (3, 6, or 24 hours). We observed increased expression of *ISG15* and *IFIT1* following exogenous IFN-λ3 treatment in a time-dependent manner (**Figure 1D,E)**. To further evaluate the antiviral response following IFN-λ3 treatment in the context of RSV infection, cells were treated with IFN-λ3 for 24 hours prior to RSV infection, and the expression of *ISG15* and *IFIT1* was measured at 48 hours post-infection. RSV induced a robust *ISG15* expression in bronchial epithelial cells, similar to cells treated with IFN-λ3 alone (**Figure 1F)**. Also, IFN-λ3 treatment prior to RSV infection maintained *ISG15* levels upregulated throughout 48 hours of infection (**Figure 1F**). Similarly, RSV infection upregulated *IFIT1* expression; however, IFN-λ3 was a more potent inducer compared to RSV alone (**Figure 1G)**. Interestingly, treating bronchial epithelial cells with IFN-λ3 prior to infection induced higher levels of *IFIT1* expression when compared with RSV alone (**Figure 1G**). These data indicate that exogenous IFN-λ3 treatment induces a robust and sustained (up to 3 days) antiviral ISG expression in a time-dependent manner, and that treating human bronchial epithelial cells with IFN-λ3 induces an antiviral state, which would provide protection against RSV infection.

**Figure 1.**
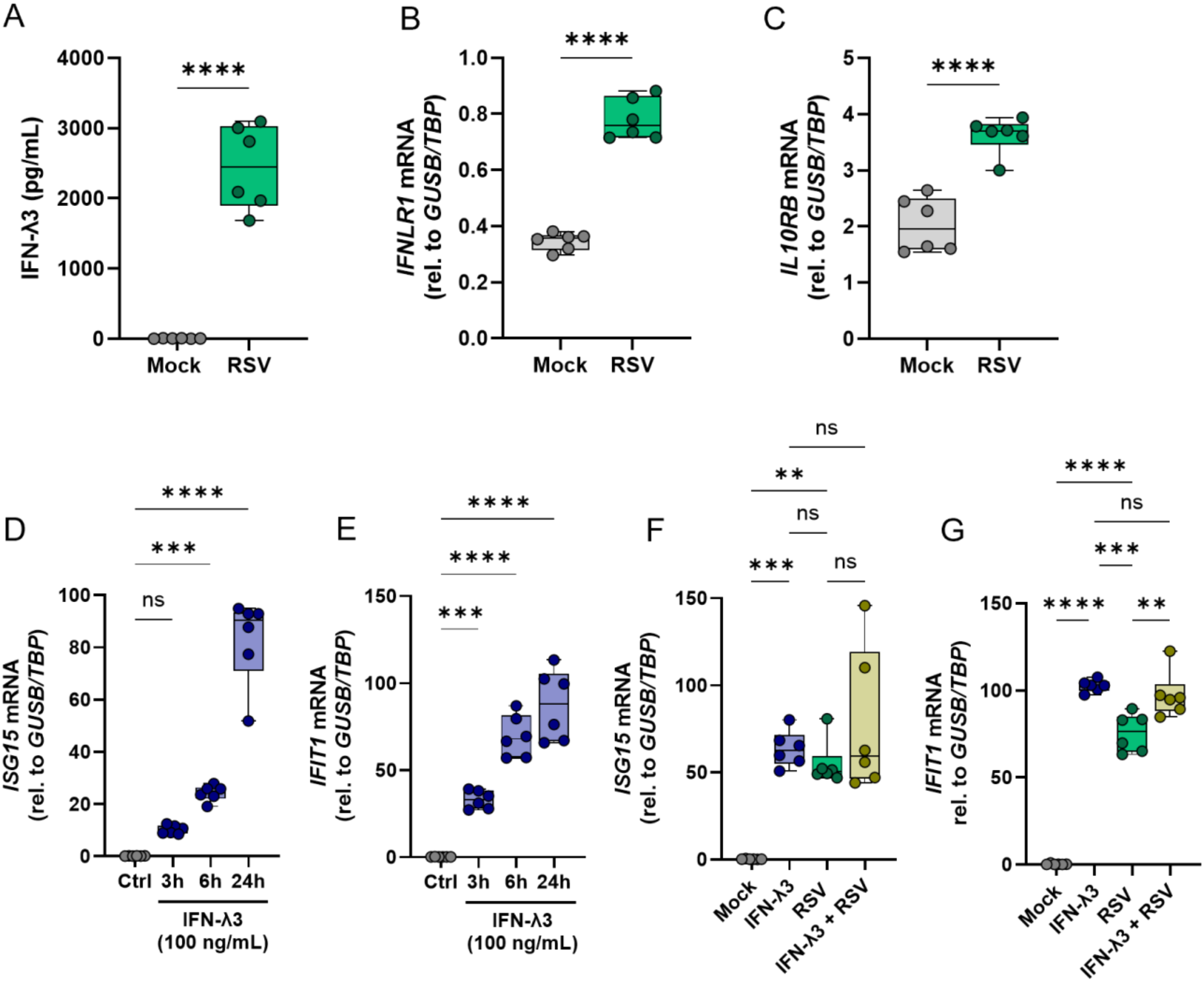
IFN-λ receptor and ISG expression in human bronchial epithelial cells during RSV infection. **(A)** Human bronchial epithelial cells (HBEC3-KT) (1.5×10^4^ cells/well) were seeded in 96-well plates overnight. Then, cells were treated with media (mock) or infected with RSV-GFP (MOI 2) and at 48 hours post-infection (hpi), cell culture supernatants were collected and IFN-λ3 levels were measured by ELISA. **(B,C)** HBEC3-KT cells (3×10^4^ cells/well) were seeded in 24-well plates overnight, and mock-infected or infected with RSV-GFP (MOI 2). RNA was isolated from cells collected at 48 hpi, and the expression of *IFNLR1* and *IL10RB* mRNA was measured by RT-qPCR. The expression of *IFNLR1* and *IL10RB* was normalized to geometric means of reference genes (*GUSB* and *TBP*). (**D-G)** HBEC3-KT cells (1×10^5^ cells/well) were seeded in 24-well plates overnight. **(D,E)** Cells were treated with media (control, Ctrl) or IFN-λ3 (100 ng/mL), and RNA was collected at 3, 6, or 24 h post IFN-λ3 treatment and the expression of *ISG15* and *IFIT1* was measured by RT-qPCR. **(F,G)** Cells were treated with media (mock) or IFN-λ3 (100 ng/mL) and infected with RSV (MOI 2) 24 h after treatment. RNA was collected at 48 hpi, and the expression of *ISG15* and *IFIT1* was measured by RT-qPCR. The relative expression of ISGs is shown after normalization to the geometric means of 2 reference genes (*GUSB* and *TBP*). Data are pooled from 2 independent experiments performed in triplicate. Box and whiskers plots show minimum to maximum values and line at the median. Data were analyzed with unpaired t-test (**A-C**), or one-way ANOVA with Dunnett’s multiple comparisons test (**D,E**) or Tukey’s multiple comparisons test (**F,G**). **p=0.0050, ***p≤0.0007, ****p<0.0001. ns = not significant.

### Prophylactic treatment with IFN-λ3 reduces RSV replication in human airway epithelial cells

To determine if exogenous treatment with IFN-λ3 would protect human bronchial epithelial cells from RSV infection, HBEC3-KT cells were treated with different concentrations of IFN-λ3 (10, 25, 50, 75, or 100 ng/mL) for 24 hours prior to infection with RSV-GFP. At 48 hours post-infection, all IFN-λ3 concentrations significantly reduced RSV infection rate (**Figure 2A,B)**. To further confirm the effect of IFN-λ3 on RSV replication in human bronchial epithelial cells, HBEC3-KT cells were treated with 100 ng/mL of IFN-λ3 at 24 hours prior to infection, and culture supernatants and cell lysates were collected to determine RSV titer and RSV F protein expression, respectively. Prophylactic treatment with IFN-λ3 potently decreased RSV titer (**Figure 2C)**, and RSV F protein expression was sharply diminished in cells treated with IFN-λ3 (**Figure 2D**). To expand our antiviral effects of IFN-λ3 against RSV infection beyond bronchial epithelial cells, human alveolar epithelial A549 cells were treated with different concentrations of IFN-λ3 (10, 25, 50, 75, or 100 ng/mL) for 24 hours prior to RSV infection to quantify infection rate and infectious viral titer. Prophylactic treatment with IFN-λ3 resulted in a concentration-dependent protection against RSV infection in A549 cells, with the greatest protection observed at 100 ng/mL (**Supplementary Figure 2A,B)**. Additionally, IFN-λ3 treatment also significantly reduced infectious RSV titer compared with no treatment (**Supplementary Figure 2C**). Severe RSV disease is associated with excessive airway pro-inflammatory cytokine release(42). IFN-λs can mediate antiviral defense with less inflammation compared to type I IFNs in the context of influenza infection(28,43), but whether IFN-λ modulates inflammatory cytokine production during RSV infection is not well known. Therefore, we sought to evaluate the effects of exogenous IFN-λ3 on RSV-induced inflammatory cytokine release in human bronchial epithelial cells. HBEC3-KT cells were treated with IFN-λ3 for 24 hours pre-RSV infection, and cell culture supernatants were collected at 48 hours post-infection to measure TNF and IL-6 release. We observed that the prophylactic treatment with IFN-λ3 does not alter the release of TNF or IL-6 promoted by RSV infection (**Figure 2E,F)**. Collectively, these data demonstrate that prophylactic treatment with IFN-λ3 potently impairs RSV infection and replication but does not affect inflammatory cytokine release from infected bronchial epithelial cells.

**Figure 2.**
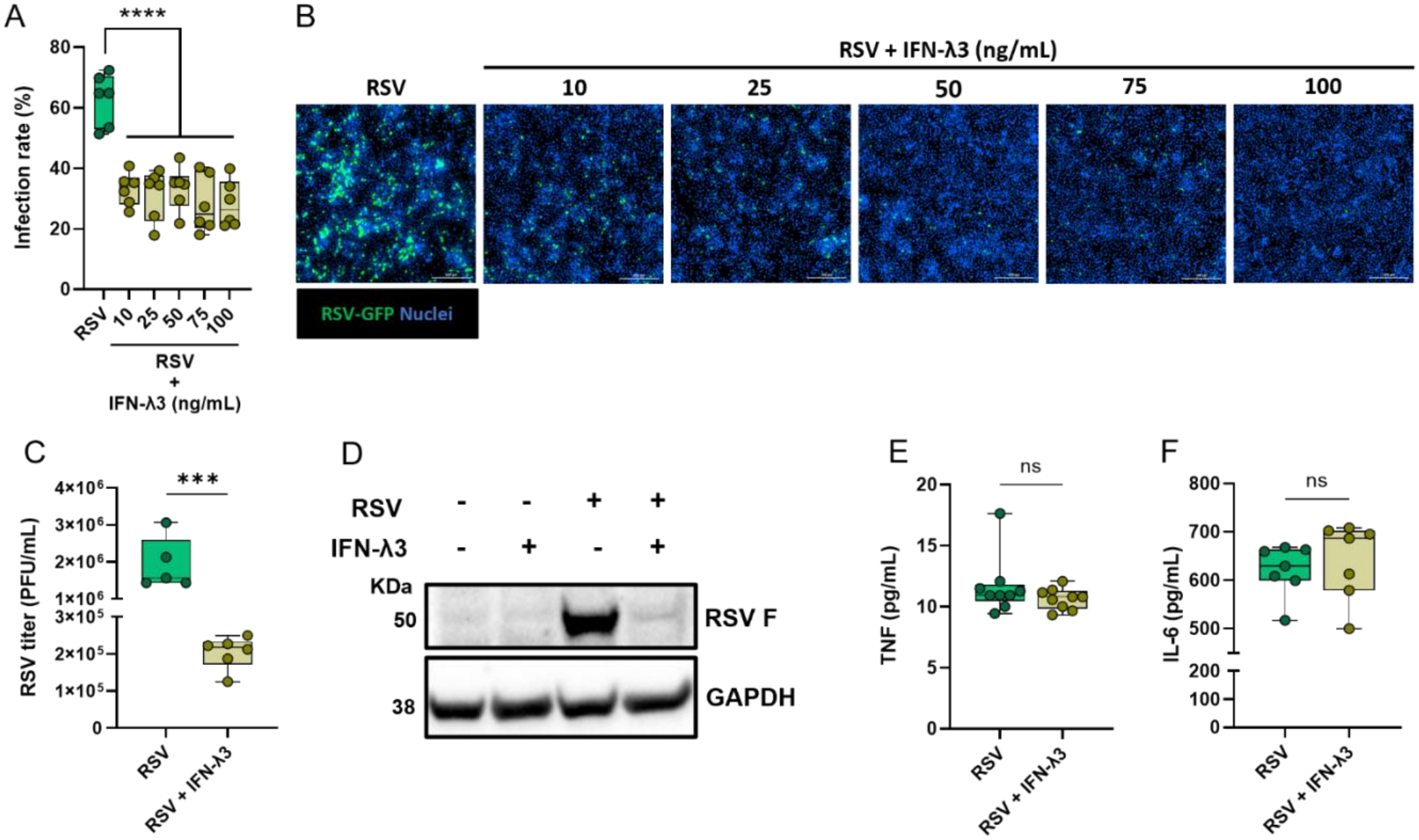
Prophylactic treatment with IFN-λ3 reduces RSV replication in human airway epithelial cells. **(A-C)** HBEC3-KT cells (1.5×10^4^ cells/well) were seeded in 96-well plates overnight. **(A, B)** Cells were treated with media alone or different concentrations of IFN-λ3 (10, 25, 50, 75, or 100 ng/mL) for 24 h and infected with RSV-GFP (MOI 2) for 48 h. Cells were then labeled with Hoechst 33342 (1 µg/mL), and GFP and Hoechst signals were detected via confocal fluorescence microscopy. Infection rate was calculated as the percentage of GFP^+^Hoechst^+^/total Hoechst^+^ cells. Scale bar=200 µm. **(C)** Cells were treated with IFN-λ3 (100 ng/mL) and infected with RSV-GFP (MOI 2) 24 h after treatment. At 48 hpi, cell lysates and supernatants were collected, RSV titer was determined by plaque assay and expressed as PFU/mL. **(D)** HBEC3-KT cells (7.5×10^5^ cells/dish) were seeded in 60mm dishes overnight. Cells were treated with IFN-λ3 (100 ng/mL) for 24 h and infected with RSV (MOI 2) for 48 h. Afterwards, proteins were extracted from whole cell lysates, and RSV fusion (F) protein expression was determined by Western blotting. **(E,F)** HBEC3-KT cells (1×10^5^ cells/well) were seeded in 24-well plates overnight. Cells were treated with IFN-λ3 (100 ng/mL) and infected with RSV (MOI 2) 24 h after treatment. At 48 hpi, cell culture supernatants were collected, and TNF and IL-6 levels were measured by ELISA. Data are pooled (**A,C,E,F**) or representative (**B,D**) from two independent experiments performed in triplicate. Box and whiskers plots show minimum to maximum values and line at the median. Results were analyzed using one-way ANOVA with Dunnett’s multiple comparisons test **(A)** or unpaired t-test **(C,E,F).** ***p<0.001, ****p<0.0001. ns = not significant.

### Timing of IFN-λ3 treatment is critical for protection against *in vitro* RSV infection

Recent studies showed that the timing of IFN-λ treatment is an important determinant of host protection against different viruses(44,45). Thus, we sought to examine how different IFN-λ3 treatment regimens affect RSV infection in bronchial epithelial cells. HBEC3-KT cells were treated with IFN-λ3 (100 ng/mL) for different timepoints prior to RSV infection. Our results show that IFN-λ3 impairs RSV infection in a time-dependent manner, with the most prominent protection observed at 24 hours pre-infection (**Figure 3A**), which correlates with the highest induction of ISGs (**Figure 1D,E**). Next, HBEC3-KT cells were treated with different concentrations of IFN-λ3 (10, 25, 50, 75, and 100 ng/mL) 24 hours post-RSV infection and infection rate was determined at 48 hours post-infection. HBEC3-KT cells were not protected against RSV infection following therapeutic treatment with IFN-λ3 (**Figure 3B,C**). We performed the same experiments using A549 cells and found that IFN-λ3 decreases RSV infection only when administered at 24 hours prior to infection (**Supplementary Figure 3A**). Similar to HBEC3-KT cells, the therapeutic treatment with IFN-λ3 was not able to protect A549 cells from RSV infection (**Supplementary Figure 3B**). Altogether, these results show that the timing of IFN-λ3 treatment is critical for its efficacy against RSV infection in bronchial and alveolar epithelial cells.

**Figure 3.**
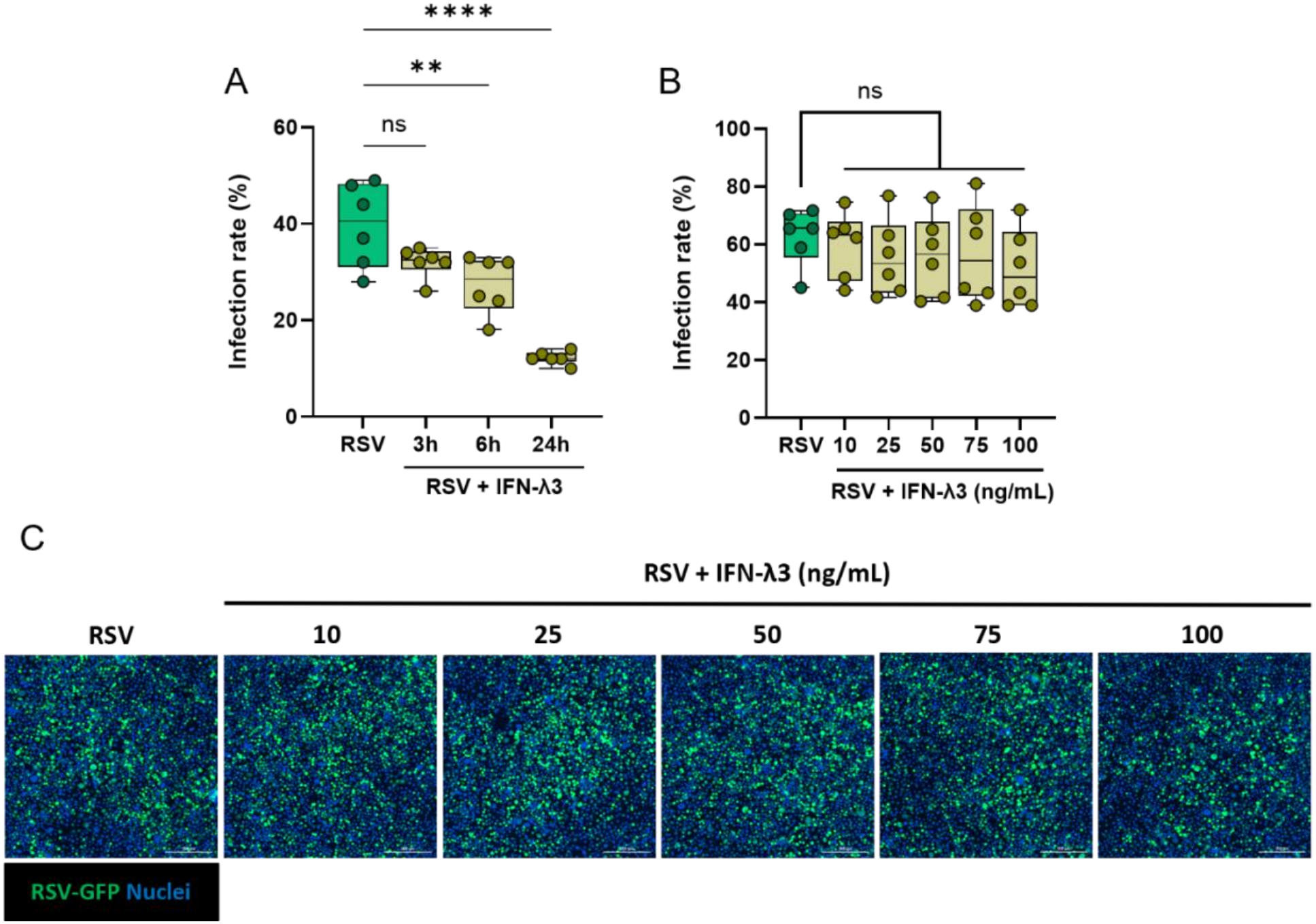
Timing of IFN-λ3 treatment is critical for protection against RSV infection. **(A-C)** HBEC3-KT cells (1.5×10^4^ cells/well) were seeded in 96-well plates overnight. **(A)** Cells were treated with or without IFN-λ3 (100 ng/mL) and infected with RSV-GFP (MOI 2) at either 3, 6, or 24 h post-treatment. At 48 hpi, cells were labeled with Hoechst 33342 (1 µg/mL). **(B,C)** Cells were infected with RSV-GFP (MOI 2) for 24 h and then treated with media alone or different concentrations of IFN-λ3 (10, 25, 50, 75, or 100 ng/mL). At 48 hpi, cells were labeled with Hoechst 33342 (1 µg/mL), and GFP and Hoechst signals were detected by confocal fluorescence microscopy. Infection rate was calculated as the percentage of GFP^+^Hoechst^+^/total Hoechst^+^ cells. Data are pooled (**A,B**) from two independent experiments performed in triplicate. Box and whiskers plots show minimum to maximum values and line at the median. Images (**C**) are representative of two independent experiments. Data were analyzed using one-way ANOVA with Dunnett’s multiple comparisons test (**A**) or Tukey’s multiple comparisons test (**B**). **p=0.0028, ****p<0.0001. ns = not significant. Scale bar=200 µm.

### Prophylactic IFN-λ3 decreases RSV viral titer and inflammatory cytokines in primary human macrophages

Alveolar macrophages play a central role in respiratory viral infections by regulating antiviral responses, modulating inflammation, and bridging innate and adaptive immunity(46). To investigate the effects of exogenous IFN-λ3 on RSV infection of macrophages, we used human monocyte-derived macrophages as a surrogate model. CD14^+^ monocytes were isolated from healthy donors and M-CSF was added for the differentiation to monocyte-derived macrophages (MDMs). MDMs were treated with IFN-λ3 for 24 h prior to RSV-GFP infection (**Figure 4A**). To first determine the responsiveness of MDMs to IFN-λ3, we measured *IFIT1* expression by an average of 112-fold. We observed that treating MDMs with IFN-λ3 (100 ng/mL) potently promoted *IFIT1* mRNA expression (**Figure 4B**), indicating that these cells are highly responsive to IFN-λ3. Next, MDMs were treated with IFN-λ3 24 hours prior to RSV infection, and RSV infection rate, infectious viral titer, and inflammatory cytokines were quantified at 48 hours post-infection. Our results show that the prophylactic treatment with IFN-λ3 significantly reduced RSV infection of MDMs, as visualized by GFP expression and determination of infection rate (**Figure 4C,D**). Additionally, infectious RSV viral load was drastically reduced following IFN-λ3 treatment (**Figure 4E**). Importantly, IFN-λ3 treatment also significantly decreased the secretion of pro-inflammatory cytokines TNF and IL-6 secretion during RSV infection of MDMs (**Figure 4F,G**). Overall, these results indicate that primary human macrophages are highly responsive to IFN-λ3 and that the prophylactic treatment with IFN-λ3 has a potent antiviral activity against RSV infection by inhibiting RSV replication and preventing RSV-induced inflammatory cytokine release in these cells.

**Figure 4.**
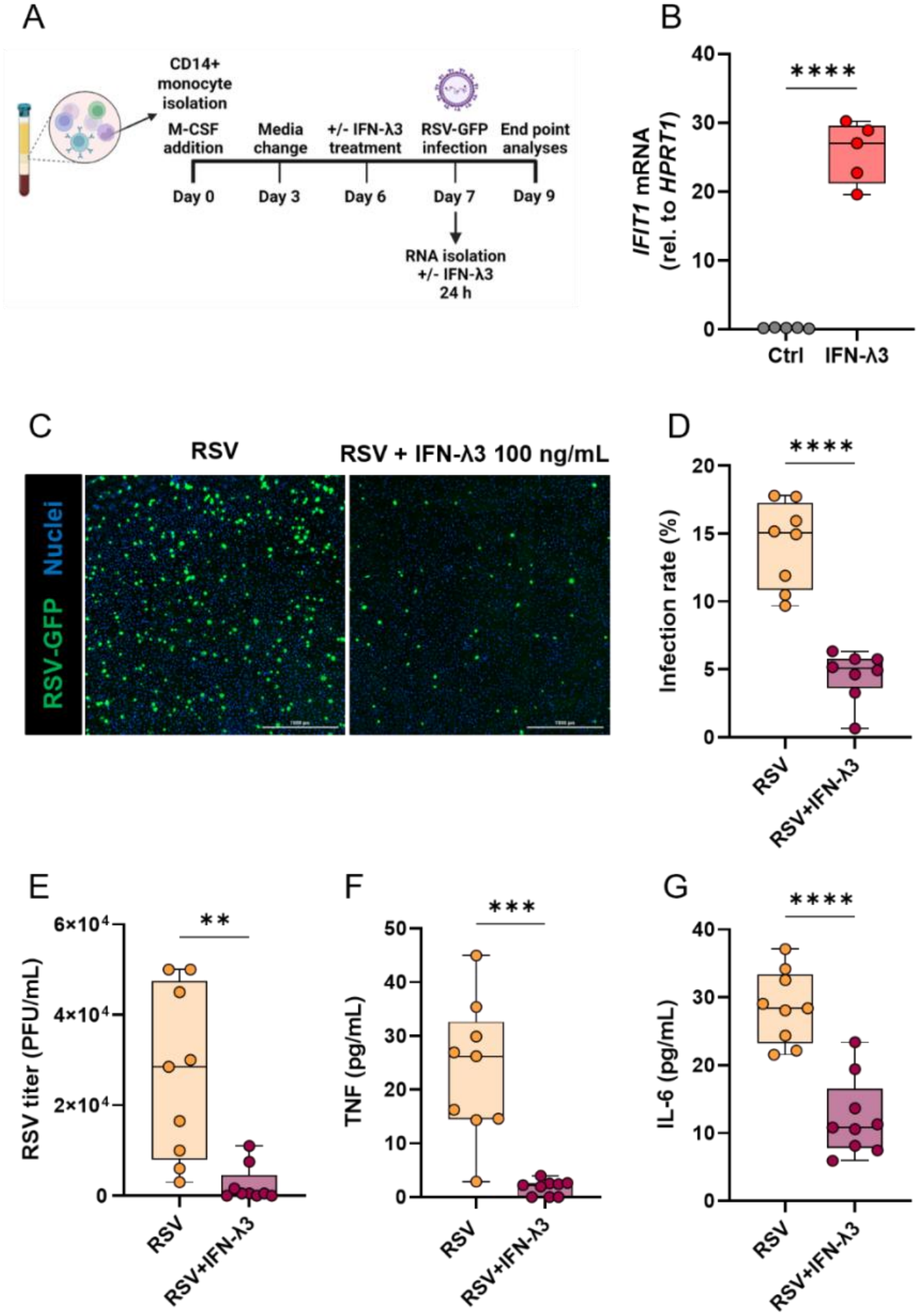
Prophylactic IFN-λ3 decreases RSV viral load and inflammatory cytokines in primary human macrophages. **(A-G)** CD14^+^ monocytes were isolated and differentiated with M-CSF for 6 days in a 96-well plate (8×10^4^ cells/well). Cells were then treated with media or IFN-λ3 (100 ng/mL) for 24 h prior to either RNA isolation to check responsiveness or prior to infection with RSV-GFP (MOI 0.5). **(B)** Cells were treated with media alone or IFN-λ3 (100 ng/mL) for 24 h and *IFIT1* expression was measured by RT-qPCR. Relative expression values are shown as box and whiskers plots with minimum to maximum values and line at the median after normalization to *HPRT1*. Each data point represents macrophages from a different healthy donor. **(C,D)** At 48 hpi, cells were labeled with Hoechst 33342 (1µg/mL), and GFP and Hoechst fluorescence were visualized by confocal fluorescence microscopy **(C)**. The infection rate was calculated as the percentage of GFP^+^Hoechst^+^/total Hoechst^+^ cells **(D)**. **(E)** Cell lysates and supernatants were collected, and RSV titer was determined by plaque assay. **(F,G)** Macrophage supernatants were collected, and TNF **(F)** and IL-6 **(G)** levels were measured by ELISA. Images (**C**) are representative of three independent experiments. Individual data points (**D-G**) are presented from MDMs derived from 3 different healthy donors run in triplicate. Data were analyzed with unpaired t-test. **p=0.0016, ***p=0.0001, ****p<0.0001.

### Prophylactic treatment with intranasal IFN-λ3 reduces lung RSV viral load and immunopathology

To investigate the potential antiviral activity of IFN-λ3 during *in vivo* RSV infection, we first analyzed downstream ISG15 induction in mouse lungs in the absence of infection. Mice were treated intranasally with PBS, or a single dose of either IFN-λ3 or IFN-α2, where IFN-α2 was used as a positive control for ISG induction. After 24 h, lungs were collected and ISG15 protein levels were determined by immunofluorescence staining. We observed that intranasal IFN-λ3 selectively upregulated ISG15 expression in the airway epithelium, whereas IFN-α2 induced widespread ISG15 expression throughout the lung parenchyma (**Figure 5A, Supplementary Figure 4**). We also stained lung sections of mice treated with PBS, IFN-λ3 or IFN-α2 with H&E to determine lung inflammation scores, and we found that intranasal IFN-λ3 did not induce a significant increase in peribronchial or perivascular inflammation scores compared to PBS controls, while intranasal IFN-α2 did promote an increase in both peribronchial and perivascular inflammation scores (**Figure 5B,C**).

**Figure 5.**
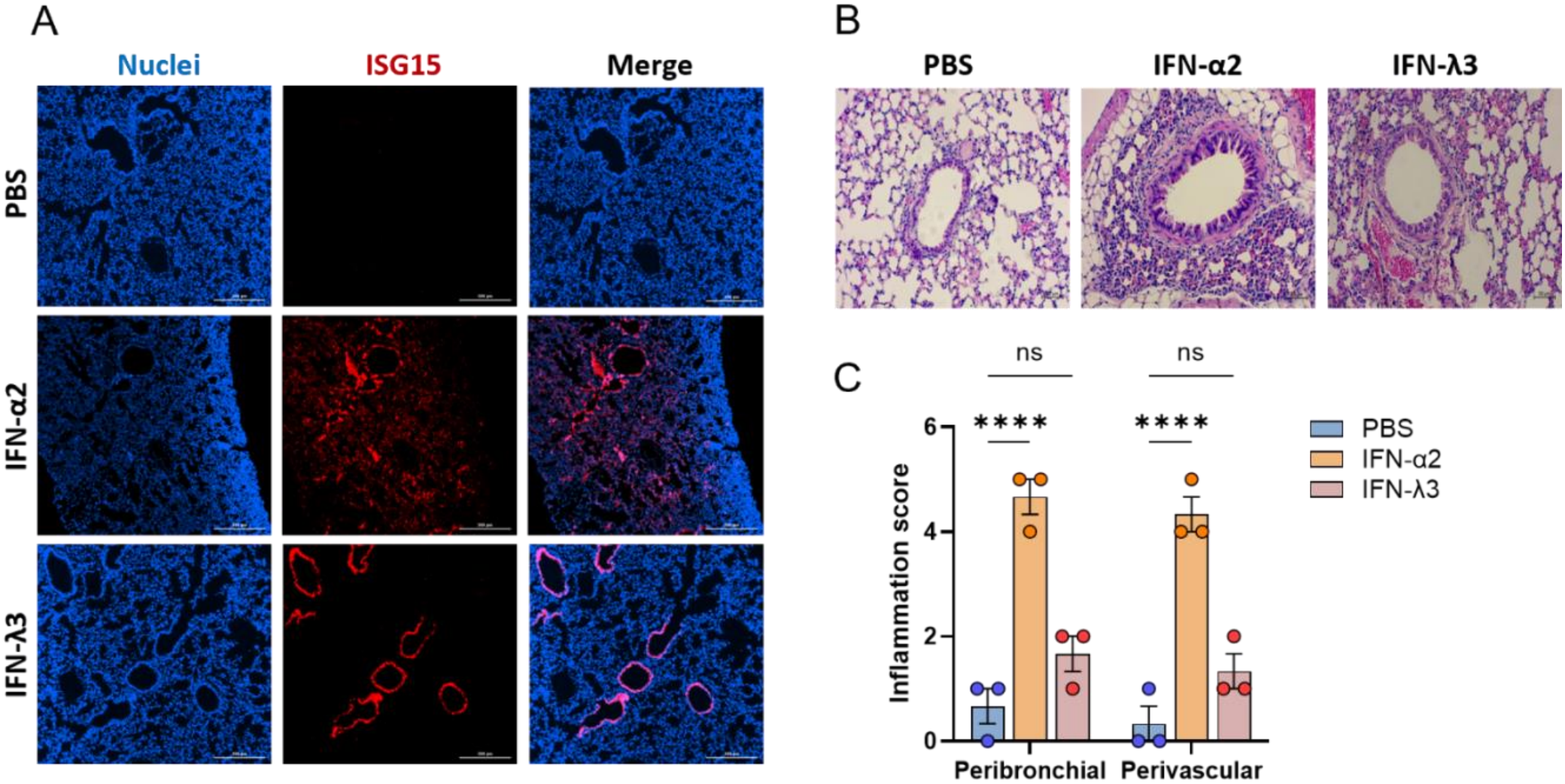
IFN-λ3 selectively upregulates ISG15 expression in mouse airway epithelium. BALB/c mice were administered 50 µL of recombinant mouse IFN-λ3 (5 µg/animal), IFN-α2 (5 µg/animal) or PBS intranasally. Twenty-four hours later, left lungs were collected. **(A)** ISG15 expression (red) was determined by confocal fluorescence microscopy. Hoechst nuclear stain is shown in blue. Representative images at 10X magnification (scale bar = 300 µm). **(B)** Representative images of H&E-stained lung tissue sections at 40X magnification (scale bar = 50 µm). **(C)** Quantification of peribronchial and perivascular inflammation scores respective to histological images shown in B (n = 3). Data are presented as mean ± SEM. Each dot represents an individual mouse. ****p<0.0001. ns = not significant.

We next evaluated the protective activity of exogenous IFN-λ3 against RSV-induced disease and lung inflammation in mice. Mice were administered a single dose of intranasal IFN-λ3 1 day prior to RSV infection (**Figure 6A**). Intranasal administration of IFN-λ3 showed a trend in protecting mice from RSV-induced weight loss, although not significantly (**Figure 6B**). However, the prophylactic treatment with IFN-λ3 significantly decreased RSV *NS1* (non-structural gene 1) mRNA expression (**Figure 6C**) and infectious viral load (**Figure 6D**) in the lung tissue. Consistent with the reduction in infectious virus, we found markedly attenuated expression of ISGs, including *Ifit1*, *Isg15* and *Pkr*, in lung tissues of RSV-infected IFN-λ3-treated mice (**Figure 6E-G**). In contrast, we detected abundant *Ifit1*, *Isg15* and *Pkr* expression in lungs of RSV-infected vehicle-treated mice (**Figure 6E-G**), likely resulting from high RSV viral load. To further determine the impact of prophylactic treatment with intranasal IFN-λ3 on RSV-induced lung immunopathology, we assessed immune cell infiltration in BAL samples of infected mice treated with IFN-λ3 or vehicle. We observed a significant decrease in neutrophil numbers in BAL fluid from RSV-infected mice treated with IFN-λ3 compared to vehicle-treated mice (**Figure 6H**), while no changes in the numbers of macrophages or lymphocytes were observed between IFN-λ3- and vehicle-treated mice (**Figure 6I,J**). To directly assess the effect of IFN-λ3 on RSV-triggered lung pathology, we performed histological analyses on H&E-stained lung sections and determined peribronchial and perivascular inflammation scores. RSV-infected mice prophylactically treated with intranasal IFN-λ3 displayed a significant decrease in both lung peribronchial and perivascular inflammation scores compared to vehicle-treated mice (**Figure 6K**). Measurement of inflammatory cytokine and chemokine gene expression in lung homogenates showed significantly decreased levels of *Tnf*, *Il6*, *Il1b* and *Cxcl1* in RSV-infected IFN-λ3-treated mice (**Figure 6L-O**). These results suggest that the prophylactic treatment with intranasal IFN-λ3 can protect mice against RSV infection, contributing to significantly reduced lung inflammation and pathology.

**Figure 6.**
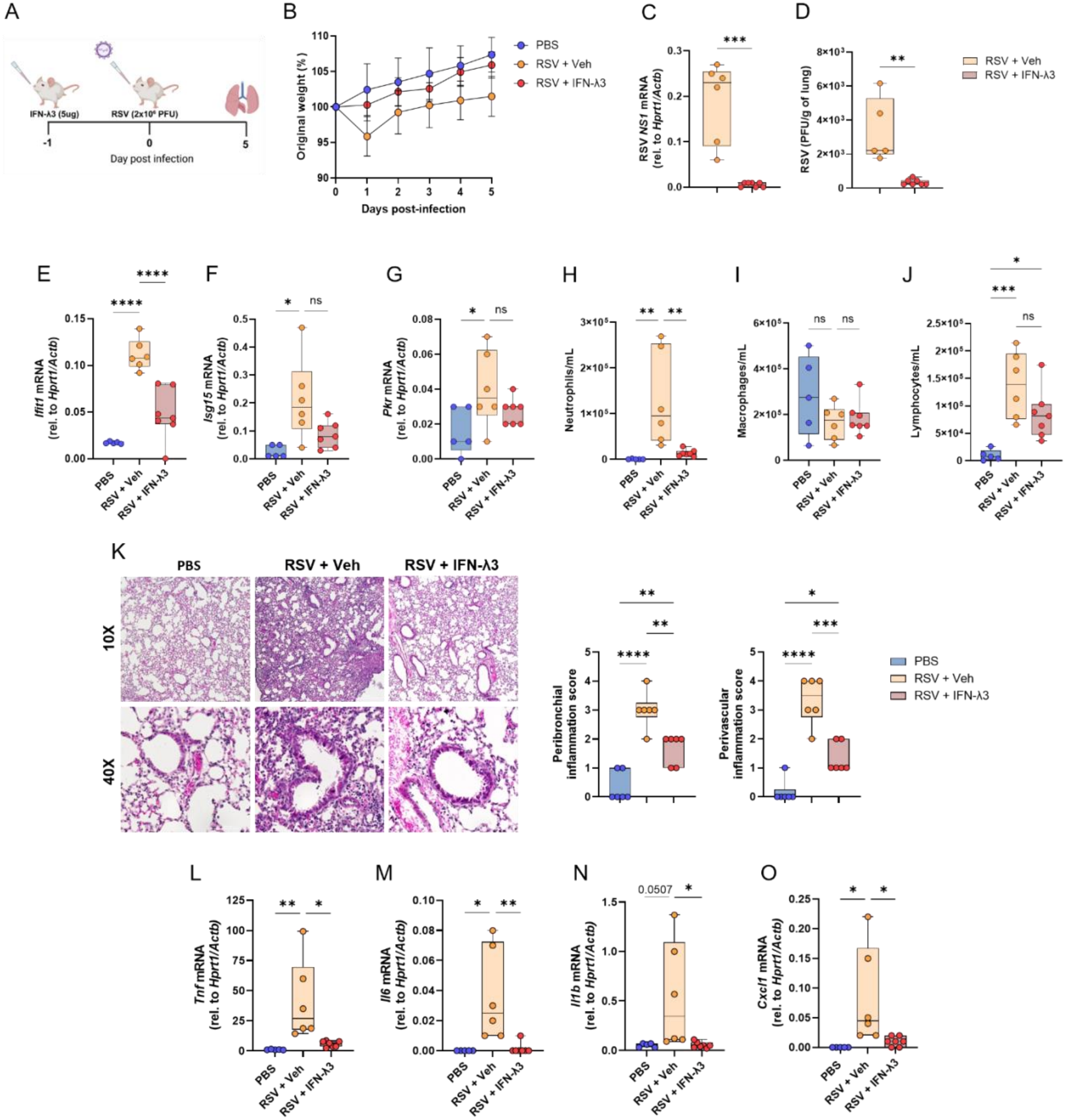
Prophylactic treatment with intranasal IFN-λ3 reduces lung RSV viral load and immunopathology. **(A)** BALB/c mice were administered 50 µL of recombinant mouse IFN-λ3 (5 µg/animal) intranasally 1 day before being infected with RSV strain A2 (2×10^6^ PFU/animal) intranasally. Data analysis was performed 5 days post-infection. **(B)** Percentage of body weight loss post infection relative to initial weight (day 0) (n = 5-7). **(C)** RSV *NS1* mRNA expression detected by RT-qPCR in the lung tissue (n = 6-7). **(D)** Infectious RSV viral load determined by plaque assay in the lung tissue (n = 5-7). **(E-G)** Relative expression of *Ifit1* mRNA **(E)**, *Isg15* mRNA **(F)**, and *Pkr* mRNA **(G)** in lung tissue homogenates quantified by RT-qPCR (n = 5-7). **(H-J)** Absolute numbers of neutrophils **(H)**, macrophages **(I)** and lymphocytes **(J)** in bronchoalveolar lavage (BAL) fluid (n = 5-7). **(K)** Representative images of lung tissue sections stained with H&E (left), and quantification of peribronchial and perivascular inflammation scores (right) (n = 6). Top scale bars = 300 µm; bottom scale bars = 100 µm. **(L-O)** Relative expression of *Tnf* mRNA **(L)**, *Il6* mRNA **(M)**, *Il1b* mRNA **(N)** and *Cxcl1* mRNA **(O)** in lung tissue homogenates quantified by RT-qPCR (n = 5-7). Data are pooled from two independent experiments with n ≥ 3 mice per group in each experiment. Box and whiskers plots show minimum to maximum values and line at the median. Each dot represents an individual mouse. Data were analyzed using two-way ANOVA with Tukey’s multiple comparisons test (B), unpaired t-test (**C,D**) or one-way ANOVA with Tukey’s multiple comparisons test (**E-O**). *p<0.05, **p<0.01, ***p<0.001, ****p<0.0001. ns = not significant.

### Therapeutic intranasal IFN-λ3 limits RSV infection without driving lung inflammation

While some studies reported that a therapeutic single dose of IFN-λ protects mice against SARS-CoV-2 and human metapneumovirus infection(23,47), a recent study showed that a combination of prophylactic and early therapeutic administration of IFN-λ was necessary to protect mice from lethal MERS-CoV infection(44). We thus explored the therapeutic efficacy of IFN-λ3 against RSV by treating mice with a single intranasal dose of IFN-λ3 at 1 day post-infection (**Figure 7A**). The therapeutic administration of IFN-λ3 was not able to protect mice against RSV-induced weight loss (**Figure 7B**). However, therapeutic IFN-λ3 significantly reduced RSV *NS1* mRNA expression (**Figure 7C**) and infectious viral burden (**Figure 7D**) in the lungs compared with vehicle-treated mice. Interestingly, treating mice with intranasal IFN-λ3 1 day post-infection promoted a sustained expression of *Ifit1*, *Isg15* and *Pkr* mRNA in the lung tissue for up to 4 days post-infection (**Figure 7E-G**). We did not observe significant changes in the numbers of neutrophils, macrophages, or lymphocytes in BAL fluid from mice treated with IFN-λ3 compared to vehicle-treated mice, although there was a trend for decreased neutrophils (**Figure 7H-J**). Importantly, mice treated with therapeutic IFN-λ3 exhibited reduced lung histopathology and significantly decreased lung peribronchial and perivascular inflammation scores compared to vehicle-treated mice (**Figure 7K**). Consistent with these data, RSV-infected IFN-λ3-treated mice had significantly lower levels of *Il1b* mRNA in the lung tissue compared to vehicle-treated mice **(Figure 7N**), and a trend in decreased levels of *Tnf*, *Il6* and *Cxcl1* mRNA, although not significantly (**Figure 7L, M, O**). Collectively, our data suggest that a single dose of intranasal IFN-λ3 administered 1 day post-RSV infection promotes viral clearance without driving lung inflammation.

**Figure 7.**
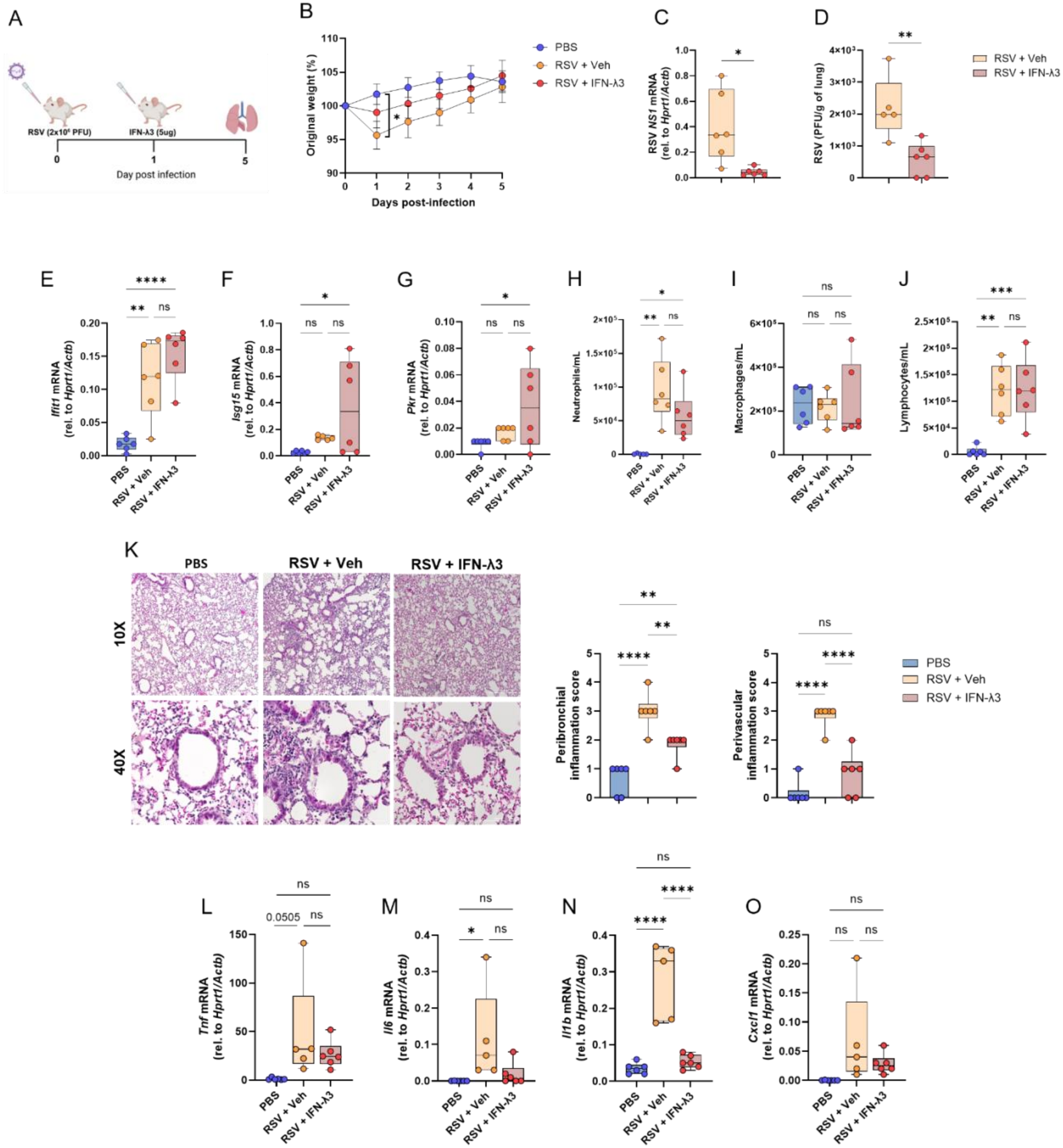
Therapeutic intranasal IFN-λ3 limits RSV infection without driving lung inflammation. **(A)** BALB/c mice were infected with RSV strain A2 (2×10^6^ PFU/animal) intranasally and 1 day later received 50 µL of recombinant mouse IFN-λ3 (5 µg/animal) intranasally. Data analysis was performed 5 days post-infection. **(B)** Percentage of body weight loss post infection relative to initial weight (day 0) (n = 5-7). **(C)** RSV *NS1* mRNA expression detected by RT-qPCR in the lung tissue (n = 6-7). **(D)** Infectious RSV viral load determined by plaque assay in the lung tissue (n = 5-7). **(E-G)** Relative expression of *Ifit1* mRNA **(E)**, *Isg15* mRNA **(F)**, and *Pkr* mRNA **(G)** in lung tissue homogenates quantified by RT-qPCR (n = 5-7). **(H-J)** Absolute numbers of neutrophils **(H)**, macrophages **(I)** and lymphocytes **(J)** in bronchoalveolar lavage (BAL) fluid (n = 5-7). **(K)** Representative images of lung tissue sections stained with H&E (left panel), and quantification of peribronchial and perivascular inflammation scores (right panel) (n = 6). Top scale bars = 300 µm; bottom scale bars = 100 µm. **(L-O)** Relative expression of *Tnf* mRNA **(L)**, *Il6* mRNA **(M)**, *Il1b* mRNA **(N)** and *Cxcl1* mRNA **(O)** in lung tissue homogenates quantified by RT-qPCR (n = 5-7). Data are pooled from two independent experiments with n ≥ 3 mice per group in each experiment. Box and whiskers plots show minimum to maximum values and line at the median. Each dot represents an individual mouse. Data were analyzed using two-way ANOVA with Tukey’s multiple comparisons test (**B**), unpaired t-test (**C,D**) or one-way ANOVA with Tukey’s multiple comparisons test (**E-O**). *p<0.05, **p<0.01, ***p=0.0009, ****p<0.0001. ns = not significant.

## Discussion

IFNs are a family of host-derived cytokines that provide crucial broad-spectrum antiviral activities as well as immunoregulatory functions(19), suggesting that they are ideal host-targeted therapies against a wide range of conditions. Current IFN therapies are predominantly based on type-I IFNs; however, the ubiquitous expression of type I IFN receptor results in a wide range of associated systemic adverse effects (48–52). As a result, type III IFN therapies have been gaining increasing relevance against viral infections due to their restricted IFN-λR1 distribution and immunomodulatory functions, potentially providing targeted antiviral protection with reduced risk of immunopathology and adverse effects. In this study, we investigated the antiviral and anti-inflammatory effects of IFN-λ3 against *in vitro* and *in vivo* RSV infection. We demonstrate that prophylactic IFN-λ3 protects both human bronchial epithelial cells and macrophages against *in vitro* RSV infection. In a mouse model, intranasal IFN-λ3 administered either before or after infection markedly decreases lung viral loads and reduces RSV-induced lung immunopathology and inflammation.

IFN-λs are characterized into 4 subtypes: IFN-λ1, 2, 3, and 4(53,54), with IFN-λ3 generally considered to confer the greatest antiviral activity among IFN-λ1, 2, and 3(55,56), while the most recently discovered IFN-λ4 that is poorly secreted can induce a induce a more rapid, but less sustained antiviral activity compared with the other IFN-λ subtypes(57). In the context of RSV infection, prior studies have shown that prophylactic treatment with IFN-λ1 and IFN-λ4 protected human airway epithelial cells from RSV infection by limiting viral replication(58–60). However, the antiviral effects of IFN-λ3 against RSV infection have not been investigated across multiple cell types or *in vivo*(55). We demonstrate that prophylactic treatment of IFN-λ3 confers potent antiviral protection against RSV infection in human immortalized bronchial epithelial cells, A549 cells and primary human macrophages while reducing RSV-induced inflammation. It is noteworthy to mention that in our study, cells were treated with IFN-λ3 only once 24 hours before infection, while in other studies cells were treated with IFN-λ1 once before infection and then every day up to three days after infection(59), indicating that IFN-λ3 is potentially more potent against RSV infection compared with IFN-λ1. This also matches the pegylated IFN-λ1 clinical trial for acute COVID-19 where only 1 injection was needed to observe therapeutic effects(21,22).

Respiratory viruses, including rhinovirus and influenza virus, promote a strong IFN-λ response, both *in vitro* and *in vivo*(41,61). Our results corroborate these findings, as we demonstrate that RSV infection of human bronchial epithelial cells induces a robust production of IFN-λ3, along with the upregulation of IFN-λ receptors IFN-λR1 and IL-10RB, indicating an activation of the type III interferon signaling axis following detection of RSV. While IFN-λ3 upregulation following RSV infection in human airway epithelial cells was previously described, Hillyer et al. only observed increased expression of the *IFNL3* gene in the A549 cell line but not in the non-tumorigenic BEAS-2B human bronchial epithelial cell line following RSV infection(62). In our setting, RSV induces IFN-λ3 release in normal non-cancerous human bronchial epithelial cells, and increased expression of IFN-λ receptor in both human bronchial epithelial and A549 cells. Additionally, receptor upregulation following RSV infection suggests that airway epithelial cells actively enhance their responsiveness to IFN-λ signaling during infection. Nevertheless, the lack of infection resolution *in vitro* indicates insufficient induction of endogenous IFN-λ3 following RSV infection, which is likely attributed to active inhibition of IFN responses by RSV NS1 and NS2 proteins(63).

To examine the effects of exogenous IFN-λ3 on human bronchial epithelial cells, we measured the expression of two prominent and distinct antiviral ISGs, *ISG15* and *IFIT1*, following treatment with IFN-λ3. We observed a time-dependent induction of ISG expression following IFN-λ3 treatment, with 24 hours treatment inducing the greatest level of antiviral ISG upregulation. Importantly, exogenous IFN-λ3 treatment prior to RSV infection induces a robust and sustained (up to 3 days) antiviral ISG expression in bronchial epithelial cells. However, when we compared non-infected cells treated with IFN-λ3 with RSV-infected cells treated with IFN-λ3, we observed a slight but significant decrease in *IFIT1* expression. This is potentially due to RSV NS1- and NS2-mediated STAT2 downregulation(64,65) and RSV NS1-mediated inhibition of STAT1 nuclear translocation(66), both of which could result in the downregulation of IFN-λ3-induced antiviral ISG expression. However, the same RSV-mediated ISG inhibition was not observed for *ISG15* expression. This could be attributed to a differential regulation of *IFIT1* and *ISG15* expression by RSV, or it could suggest that RSV selectively antagonizes *IFIT1* expression given its direct role in inhibiting viral RNA translation(67). Prophylactic treatment with IFN-λ3 having the greatest reduction in RSV infection and replication in human airway epithelial cells was not unexpected, as RSV has multiple ways to inhibit JAK/STAT signaling downstream of the IFN-λ receptor(58,64–66). These results are in agreement with a previous study showing that either a prophylactic or a combination of prophylactic plus therapeutic treatment with IFN-λ3 protects human primary airway epithelial cells against MERS-CoV infection, while therapeutic IFN-λ3 has no effect(44). Similarly, exogenous IFN-λ1 significantly decreased influenza A virus, SARS-CoV-2 and chikungunya virus replication when administered either prophylactically or prophylactically plus therapeutically(68). While SARS-CoV-2 inhibits IFN signaling *in vitro*(26,69), studies showed that IFN-λ administered during acute COVID-19 promoted accelerated viral clearance even when patients were infected for up to 7 days before IFN-λ administration(21,22). Therefore, our results showing a potent IFN-λ3 antiviral activity against RSV *in vitro* may still have efficacy in a patient setting when IFN-λ can still signal in non-infected cells to stop virus spread and dampen inflammation. This is also supported by our *in vivo* infection experiments where IFN-λ3 has likely effects on multiple cell types and inhibition of IFN-λ3 signaling could be limited to infected cells.

Severe RSV infection is strongly associated with heightened airway inflammation characterized by increased pro-inflammatory cytokines such as IL-6, IL-8, and TNF(70–72). Type III IFNs have been shown to dampen type II airway inflammation in allergic asthma models(73–75) and did not induce pro-inflammatory cytokines by immune cells in the context of influenza infection, unlike IFN-alpha(76). Here, we found contrasting IFN-λ3 anti-inflammatory results, depending on the cell type. IFN-λ3 treatment did not affect the secretion of IL-6 and TNF from human bronchial epithelial cells during RSV infection, but significantly decreased both IL-6 and TNF production by human macrophages. Additionally, our findings show that RSV productively infected M-CSF-differentiated macrophages, and that prophylactic treatment with IFN-λ3 sharply decreased RSV infection rate and viral load. Our results corroborate with a recent study showing that IFN-λ1 decreased the production of inflammatory cytokines in GM-CSF-differentiated macrophages infected with influenza virus(77). Moreover, IFN-λ1 or IFN-λ3 was shown to promote inflammatory cytokine production from PBMCs and GM-CSF-differentiated macrophages when added directly, or throughout the monocyte to macrophage differentiation process, respectively(78,79). Therefore, the timing of IFN-λ exposure to macrophages and interactions with other cells may affect how IFN-λ can inhibit or promote inflammation.

Given the *in vitro* antiviral efficacy of prophylactic IFN-λ3 treatment, we evaluated its antiviral activity against RSV infection *in vivo*. A single dose of intranasally-delivered IFN-λ3 administered 1 day before infection showed a trend in protecting mice from RSV-induced weight loss, although not significantly, but sharply decreased infectious RSV viral load in the lung tissue. However, limiting viral replication does not always prevent virus-induced tissue damage. Here, we found that prophylactic IFN-λ3 administration significantly reduces neutrophil infiltration to the lungs, thereby suppressing RSV-induced lung immunopathology. IFN-λ3 also markedly diminished inflammatory cytokine expression in the lungs, including *Tnf*, *Il6*, *Il1b* and *Cxcl1.* The decreased expression of *Cxcl1* aligns with the impaired neutrophil recruitment observed following IFN-λ3 treatment. Similarly, IFN-λ has been shown to exhibit anti-inflammatory activities and protect mice from tissue injury following infection with different pathogens(28,35,80–82). Importantly, we observed that prophylactic IFN-λ3 attenuated the expression of ISGs in the lung tissue of infected mice, which is likely due to the reduced RSV viral load in the lungs. Unlike type I IFNs, which should be administered early after infection with respiratory viruses to be protective and avoid inflammatory side effects(43,76,83), delayed IFN-λ therapy appears to be effective against different viruses without causing inflammation(23,44,47). We found that a single therapeutic dose of intranasal IFN-λ3, administered 1 day after RSV infection, conferred protection in mice. IFN-λ3-treated mice showed less weight loss compared to mice treated with vehicle, although not significantly. Therapeutic administration of IFN-λ3 significantly impaired infectious RSV viral load and attenuated RSV-triggered lung immunopathology, as observed for decreased peribronchial and perivascular inflammation scores. However, the immunomodulatory effects of therapeutic IFN-λ3 during RSV infection are less pronounced compared to the prophylactic treatment, as it did not significantly reduce neutrophil infiltration to the lungs or expression of inflammatory cytokines (*Tnf*, *Il6* and *Cxcl1*). Therapeutic IFN-λ3 was only able to significantly impair the expression of *Il1b* mRNA in the lung tissue of RSV-infected mice. Nonetheless, therapeutic IFN-λ3 promoted a robust and persistent expression of ISGs in the lungs of infected mice, which was evident until 4 days post-infection. In our mouse model of RSV infection, prophylactic and therapeutic treatments with intranasal IFN-λ3 had broad effects across RSV replication, weight loss, lung inflammation and immunopathology, but the potency was greatest in a prophylactic therapy. Consistent with our results, IFN-λ has been shown to accelerate SARS-CoV-2 clearance in high-risk patients without dampening adaptive immunity(26). Existing clinical studies using pegylated IFN-λ1 against COVID-19, chronic hepatitis B and C have demonstrated disease protection with limited adverse events(21,22,37,84,85). Collectively, these data indicate the potential of IFN-λ therapy as a future RSV therapeutic.

In conclusion, our findings demonstrate that RSV infection upregulates IFN-λ3 and IFN-λ receptor expression in human airway epithelial cells and that prophylactic, but not therapeutic, IFN-λ3 treatment restricts RSV infection and replication *in vitro*. Exogenous IFN-λ3 induced antiviral ISG expression in a time-dependent manner, with the strongest induction corresponding to the optimal treatment timepoint. Together with our *in vivo* findings, these results establish the preclinical potential of intranasal IFN-λ3 for RSV prevention and treatment, through promotion of antiviral defenses and mitigating virus-induced lung inflammation and immunopathology.

## Materials and Methods

### Cell lines and virus preparation

Normal hTERT-immortalized human bronchial epithelial cells (HBEC3-KT; ATCC CLR-4051) were grown in Airway Epithelial Cell Basal Medium (ATCC) supplemented with Bronchial Epithelial Cell Growth Kit (ATCC) and 1% penicillin/streptomycin (Gibco). Human adenocarcinoma alveolar epithelial cell line (A549; ATCC CCL-185) and human epidermoid carcinoma cell line (HEp-2; ATCC CCL-23) were grown in MEM (Gibco) supplemented with 10% heat-inactivated fetal bovine serum (FBS) (Gibco) and 1% penicillin/streptomycin (Gibco). Cell lines were maintained at 37°C with 5% CO_2_ and passaged every 3 to 4 days.

Recombinant green fluorescent protein (GFP)-expressing RSV A2 (rgRSV224, RSV-GFP), kindly provided by Mark E. Peeples (Children’s Research Institute, Columbus, OH, USA) and Peter L. Collins (National Institute of Health, Bethesda, MD, USA), was propagated in HEp-2 cells with MEM supplemented with 2% FBS and 1% penicillin/streptomycin, as previously described(86). RSV A2 strain was purchased from ATCC (ATCC VR-1540) and propagated in HEp-2 cells with MEM supplemented with 2% FBS and 1% penicillin/streptomycin. Viral stocks were harvested upon extensive cytopathic effect and purified by centrifugation at 20,000 rpm for 2 h at 4°C. Viral stocks were aliquoted in 100 µL, snap-frozen and stored at −80°C. Vital titers were determined by plaque assay on HEp-2 cells.

### Primary human monocyte-derived macrophages

Human ethics protocols for blood collection were approved by the University of Manitoba Biomedical Research Ethics Board (#HS25252) on November 29, 2021. Human blood samples for these analyses were collected between January 28, 2026 and October 17, 2026. All blood donors gave written informed consent in accordance with the Declaration of Helsinki. Human peripheral blood mononuclear cells (PBMCs) were isolated from healthy volunteer donor blood through density gradient centrifugation with Lymphoprep (StemCell Technologies). Following PBMC isolation, CD14^+^ monocytes were purified through positive selection using the EasySep^TM^ Human CD14 Positive Selection Kit II (StemCell Technologies) and were seeded in black, flat, clear-bottom 96 well plates with RPMI 1640 medium (Gibco) supplemented with 1% FBS (Corning), 1% HEPES, 1% Glutamax, and 1% penicillin/streptomycin (all Gibco) at 37°C with 5% CO_2_. After 2.5 h incubation to allow attachment, wells were washed and media was replaced with RPMI 1640 supplemented with 10% FBS, 1% HEPES, 1% Glutamax, 1% penicillin/streptomycin, and 50 ng/mL M-CSF (BioLegend). Media was refreshed with RPMI 1640 containing 10% FBS and 50 ng/mL M-CSF after 3 days and macrophages were treated for experiments on day 6.

### RSV-GFP infection of HBEC3-KT cells, A549 cells and primary human macrophages

HBEC3-KT cells, A549 cells, and primary human macrophages were seeded to black, flat, clear-bottom 96-well plates overnight, or from the start of differentiation of monocyte-derived macrophages. Then, cells were cultured with or without human IFN-λ3 (kindly provided by Dr. Warren Wakarchuk, University of Alberta) and mock infected or infected with RSV-GFP at indicated multiplicity of infection (MOI) of 0.5-2 in media containing 2% FBS (for A549 cells) or FBS-free media (for HBEC3-KT cells and primary human macrophages) for 2 h under frequent agitation. Afterwards, media for primary human macrophages was replaced with RPMI 1640 + 10% FBS.

### Immunofluorescence and quantification of RSV-GFP infection

At 48 h post RSV-GFP infection, HBEC3-KT cells, A549 cells, or primary human macrophages were fixed with 4% paraformaldehyde and stained with Hoechst 33342 (1 µg/mL). To quantify RSV-GFP infection rate, cells were imaged using the Agilent BioTek Cytation C10 confocal imaging reader, and infection rate was calculated as the percentage of GFP^+^Hoechst^+^ cells/total Hoechst^+^ cells using Agilent BioTek Gen5 software.

### RSV plaque assay

For *in vitro* experiments, at 48 h post RSV-GFP infection, cells were harvested and subjected to 2 rapid freeze-thaw cycles for cell lysis and release of intracellular virus. Lysed cells were centrifuged, and supernatants were serially diluted and inoculated onto HEp-2 cell monolayers. Cells were imaged for GFP expression using Agilent BioTek Cytation C10 confocal imaging reader at 24 h and 48 h post-inoculation for viral titer calculation. Viral titers were expressed as plaque-forming units per milliliter (PFU/mL), as previously described(86).

### Quantification of cytokines

HBEC3-KT cell or primary human macrophage supernatants were collected, and the concentrations of IFN-λ3 (R&D Systems), TNF (Invitrogen), and IL-6 (Invitrogen) were determined by ELISA, following manufacturer’s instructions.

### Animals, RSV infection and IFN-λ3 treatment

All animal studies were approved by the Animal Care Committee (ACC) at the University of Manitoba in accordance with the Canadian Council for Animal Care guidelines (protocol #23-014). Male BALB/c mice (6–7 weeks old) were obtained from the University of Manitoba Central Animal Care Services (CACS) breeding facility. All mice were maintained in a specific pathogen-free environment under containment level 2+ biosafety precautions. For RSV infection, mice were anesthetized with 5% isoflurane and infected intranasally with RSV A2 strain (2 x 10^6^ PFU/animal). All animals were weighed daily after infection. For treatment, anesthetized mice received 50 µL of recombinant mouse IFN-λ3 (R&D Systems) (5 µg/animal) intranasally either 1 day prior to infection (prophylactic treatment) or 1 day after infection (therapeutic treatment). Vehicle control-treated mice received an equal volume of PBS + 0.1% low endotoxin BSA intranasally. Data analysis was performed 5 days post-infection.

### Bronchoalveolar lavage (BAL) fluid collection

After euthanasia, mouse tracheas were cannulated, and the lungs washed twice with 1 mL of chilled PBS 0.1% EDTA. BAL fluid was centrifuged, the supernatants collected for cytokine analysis and the pellets suspended for total and differential cell count. For differential cell counting, cytospin slides were stained with Wright-Giemsa and the counting procedure was performed in a blinded manner.

### Lung histopathological analysis

For the histopathological analysis, the left lungs were fixed in 10% neutral-buffered formalin overnight at room temperature and embedded in paraffin blocks, cut into 5-µm sections, and stained with hematoxylin and eosin (H&E). The peribronchial and perivascular inflammation was scored according to Barends et al.(87), as absent (0), minimal (1), slight (2), moderate (3), marked (4) or severe (5). Slide analysis was performed in a blinded manner.

### Determination of lung viral titers

To quantify RSV titers in the lungs of infected mice, the lungs were aseptically removed, weighed and homogenized using Tissue Ruptor II (Qiagen). Serially diluted lung homogenate supernatants were inoculated onto HEp-2 cell monolayers followed by a 1% (w/v) agarose plaque assay. Plaques were detected by incubation with a primary goat anti-RSV antibody (1:480; AB1128, Millipore) and an Alexa-Fluor Plus 647-conjugated donkey anti-goat secondary antibody (1:1000; A32849, Invitrogen). Viral titers were expressed as plaque-forming units per gram of lung (PFU/g of lung).

### Immunofluorescence staining of mouse lung tissue

Mice were anesthetized with 5% isoflurane and treated intranasally with either IFN-α2 (5 µg/animal), IFN-λ3 (5 µg/animal) or PBS as a control. Twenty-four hours later, mice were euthanized, the left lungs were removed, fixed with 10% neutral-buffered formalin for 24 h, embedded in paraffin blocks, and cut into 5-µm sections. After mounting lung sections on glass slides, tissue sections were deparaffinized and rehydrated, then microwaved for 10 minutes in Tris-EDTA buffer (10 mM Tris base, 1 mM EDTA, 0.05% Tween 20; pH 9.0) for antigen retrieval. Lung sections were incubated with CAS-Block Histochemical Reagent (Thermo Fisher) for 1 h and then incubated overnight with an antibody against ISG15 (1:100; clone 1H9L21, Invitrogen), followed by staining with Hoechst 33342 (1 µg/mL). To control for non-specific immunoglobulin binding, a matched rabbit IgG isotype control antibody was used at the same concentration as the ISG15 antibody (1:100; clone RbNP15, Invitrogen). Confocal imaging was performed with the Agilent BioTek Cytation C10 at 10X magnification and images were processed using Agilent BioTek Gen5 software.

### RNA extraction and reverse transcriptase quantitative PCR

For total RNA extraction and purification from HBEC3-KT cells, cell supernatants were removed, and cells were lysed with 300 µL of TRIzol Reagent (Invitrogen). Direct-zol RNA Miniprep kits (Zymo Research) were used to purify total RNA following the manufacturer’s instructions. cDNAs were generated using SuperScript IV VILO Master Mix (Invitrogen) following the manufacturer’s instructions. Quantitative real-time PCR was performed using *Power* SYBR Green PCR Master Mix (Applied Biosystems) on a QuantStudio 3. Thermal cycling conditions were 95°C for 10 minutes for pre-incubation, 40 cycles of 95°C for 15 seconds and 60°C for 1 minute. Human *IFNLR1*, *IL10RB*, *ISG15*, and *IFIT1* gene expression were normalized to the geometric means of *GUSB* and *TBP* or *HPRT1* reference genes expression. Relative mRNA levels were expressed as 2^-ΔCT^.

For total RNA extraction and purification from mouse lung tissue, lungs were removed, weighed and homogenized in 800 µL of TRIzol Reagent using Tissue Ruptor II. Lung homogenates were centrifuged to pellet tissue debris, and supernatants were used for further purification using Direct-zol RNA Miniprep kits. cDNAs were generated using SuperScript IV VILO Master Mix and quantitative real-time PCR was performed as described above. Mouse *Isg15*, *Pkr*, *Ifit1*, *Tnf*, *Il-6*, *Il-1β* and *Cxcl1*, and RSV *NS1* gene expression were normalized to the geometric means of *Hprt1* and *Actb* reference genes expression. Relative mRNA levels were expressed as 2^-ΔCT^. Primers used in this study are described in **Table 1**.

**Table 1.**
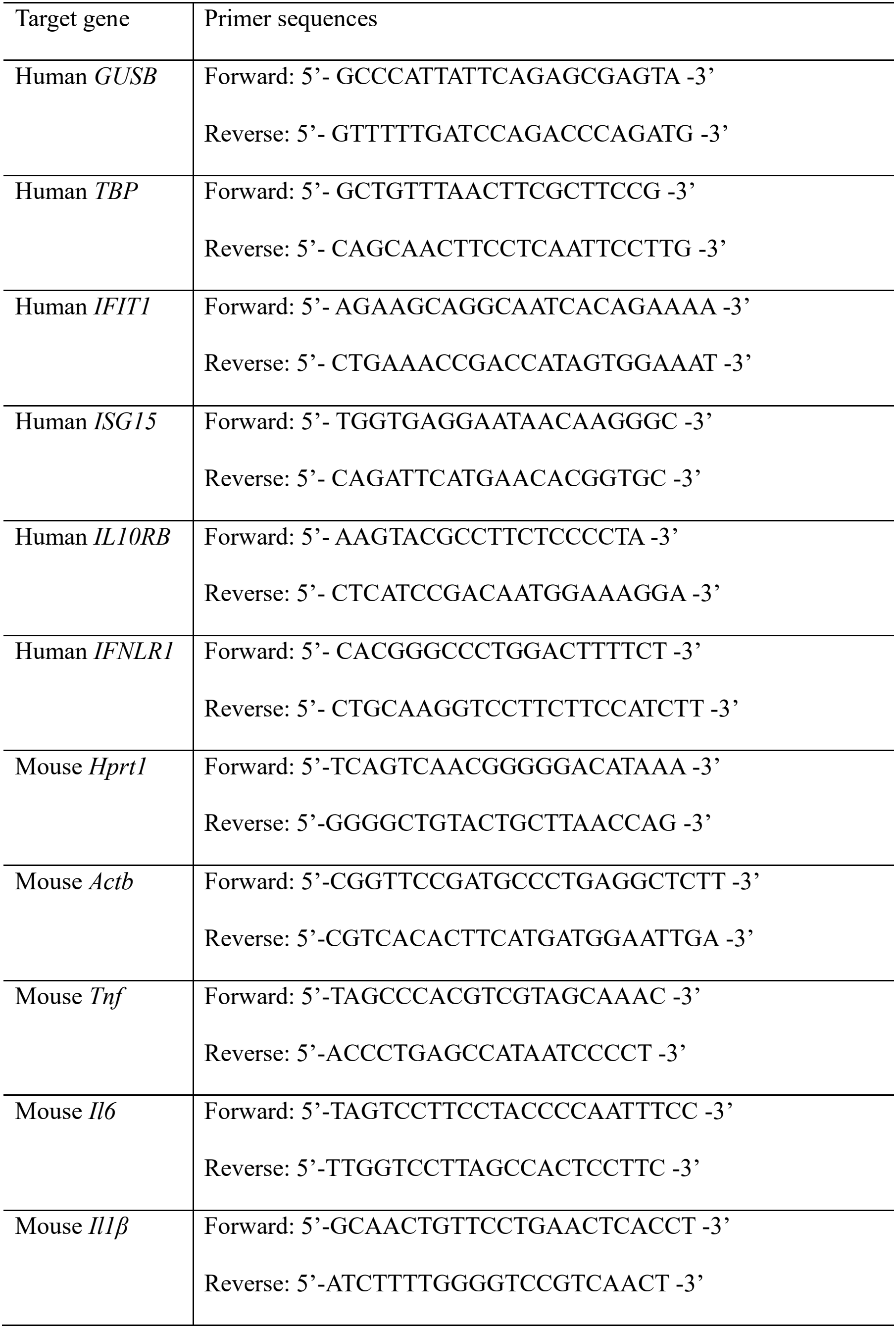
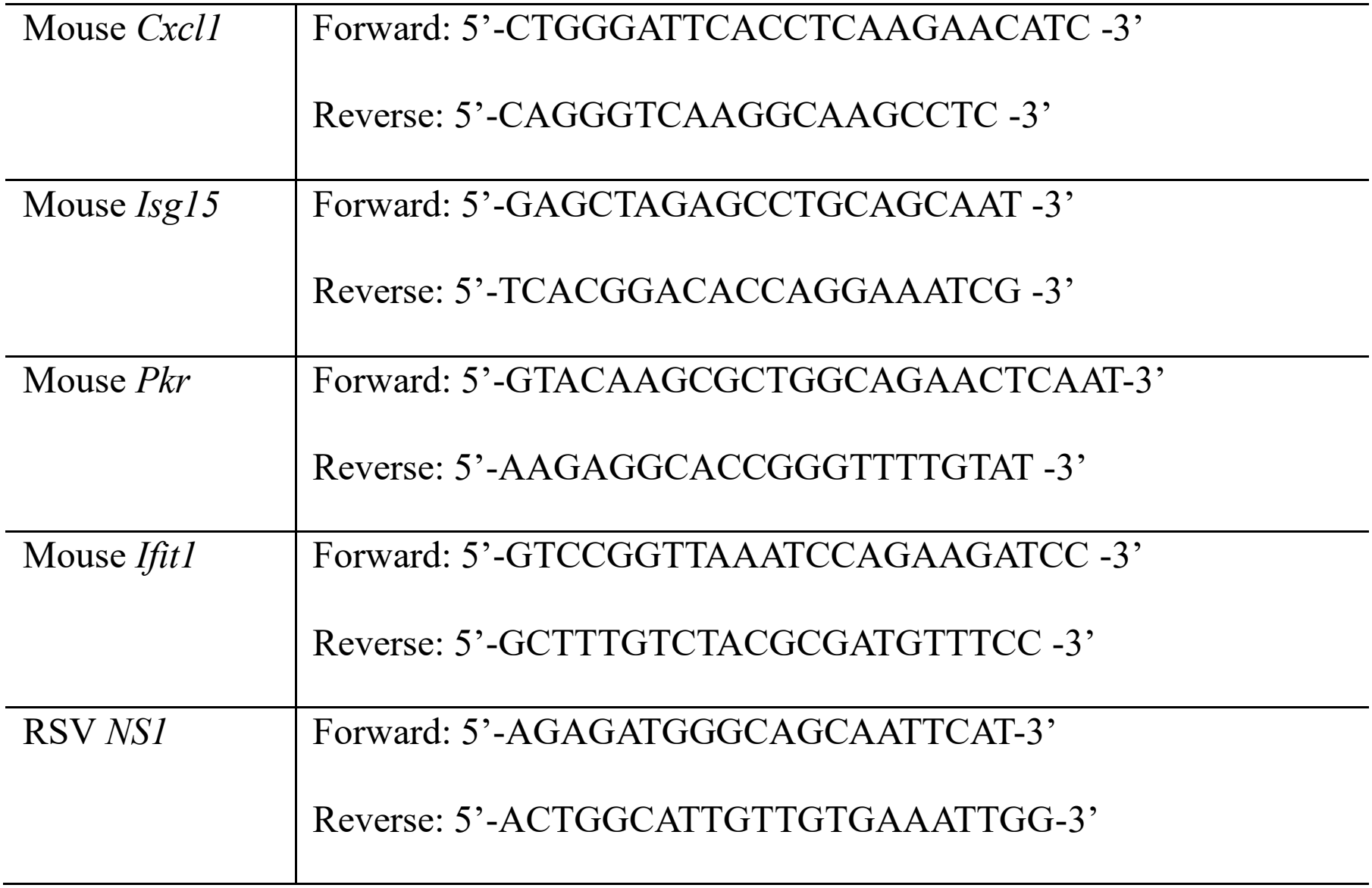
Primer sequences used in this study.

### Western Blotting

HBEC3-KT cells seeded in 60mm dishes were lysed with RIPA buffer (Thermo Scientific) supplemented with HALT Protease and Phosphatase Inhibitor Cocktail (Thermo Scientific). Lysed cells were centrifuged at 14,000×g for 10 minutes, and supernatant containing proteins from whole cell lysates were collected. Protein concentration in the samples was quantified via Pierce BCA Protein Assay Kit (Thermo Scientific), following the manufacturer’s instructions. For electrophoresis, samples were prepared with reducing agent (Invitrogen) and loading buffer (Invitrogen) and heated at 94°C for 10 minutes. Subsequently, proteins were separated via SDS-PAGE and transferred to nitrocellulose membranes with iBlot2 Gel Transfer Device (Thermo Scientific). Membranes were blocked with PBS blocking buffer (Thermo Scientific) for 1 h at room temperature prior to incubation with primary antibodies against RSV fusion protein (1:1000; PA5-22825, Invitrogen) and GAPDH (1:5000; PA1-987, Invitrogen) diluted in TBST (TBS 0.1% Tween-20) at 4°C overnight with shaking. Afterwards, membranes were washed in TBST and were incubated with goat anti-rabbit HRP secondary antibody (1:1250; 32460, Invitrogen) for 1 h at room temperature. Membranes were washed and incubated in chemiluminescent substrates (Thermo Scientific) for 5 minutes prior to obtaining images.

### Statistical analysis

Unless indicated otherwise, data are shown as box and whiskers plots with minimum to maximum values and line at the median or dot plots (with bars) showing mean ± standard error of the mean (SEM). Data are pooled from at least two independent experiments, performed in triplicate (for *in vitro* experiments) or with n ≥ 3 mice per group in each experiment (for *in vivo* experiments). Data were analyzed using GraphPad Prism 10. One-way or Two-Way ANOVA with Dunnett or Tukey’s multiple comparisons tests were used to analyze data with three or more groups, while two-tailed unpaired t-test was used to analyze data with two groups. The level of significance was set at p≤0.05.

## Acknowledgments

We thank the volunteer donors for donating their blood for this study. We thank Dr. Warren Wakarchuk from the University of Alberta for providing the recombinant human IFN-λ3 protein used for *in vitro* studies.

## Author Contributions

BNP and DMS conceived and designed the study. RL, WG, JAC, MM, YF, FS, JO and RN performed experiments. RL, WG, JAC, YF, DMS and BNP analyzed the data. RL wrote the first draft of the manuscript. BNP and DMS obtained funding for the study, provided overall supervision, and edited the manuscript. All authors reviewed and approved the final manuscript.

---

**Supplementary Figure 1.**
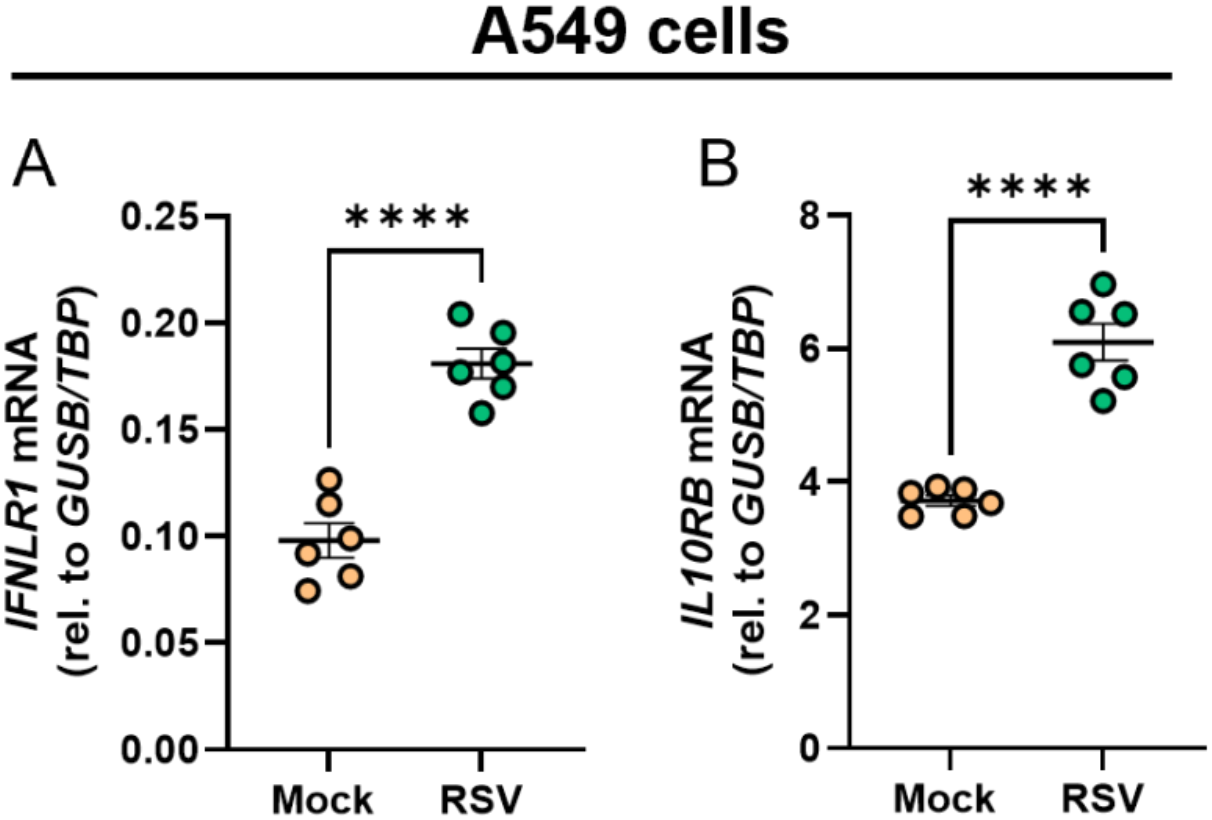
IFN-λ receptor expression induced by RSV infection in A549 cells. A549 cells (6×10^4^ cells/well) were seeded in 24-well plates overnight and infected with RSV-GFP (MOI 0.5). RNA was collected at 48 hpi, and the expression of *IFNLR1* and *IL10RB* mRNA was measured by RT-qPCR. The expression of *IFNLR1* and *IL10RB* was normalized to geometric means of 2 reference genes (*GUSB* and *TBP*). Data are pooled from 2 independent experiments performed in triplicates and expressed as mean ± SEM. Results were analyzed using unpaired t-test. ****p<0.0001.

**Supplementary Figure 2.**
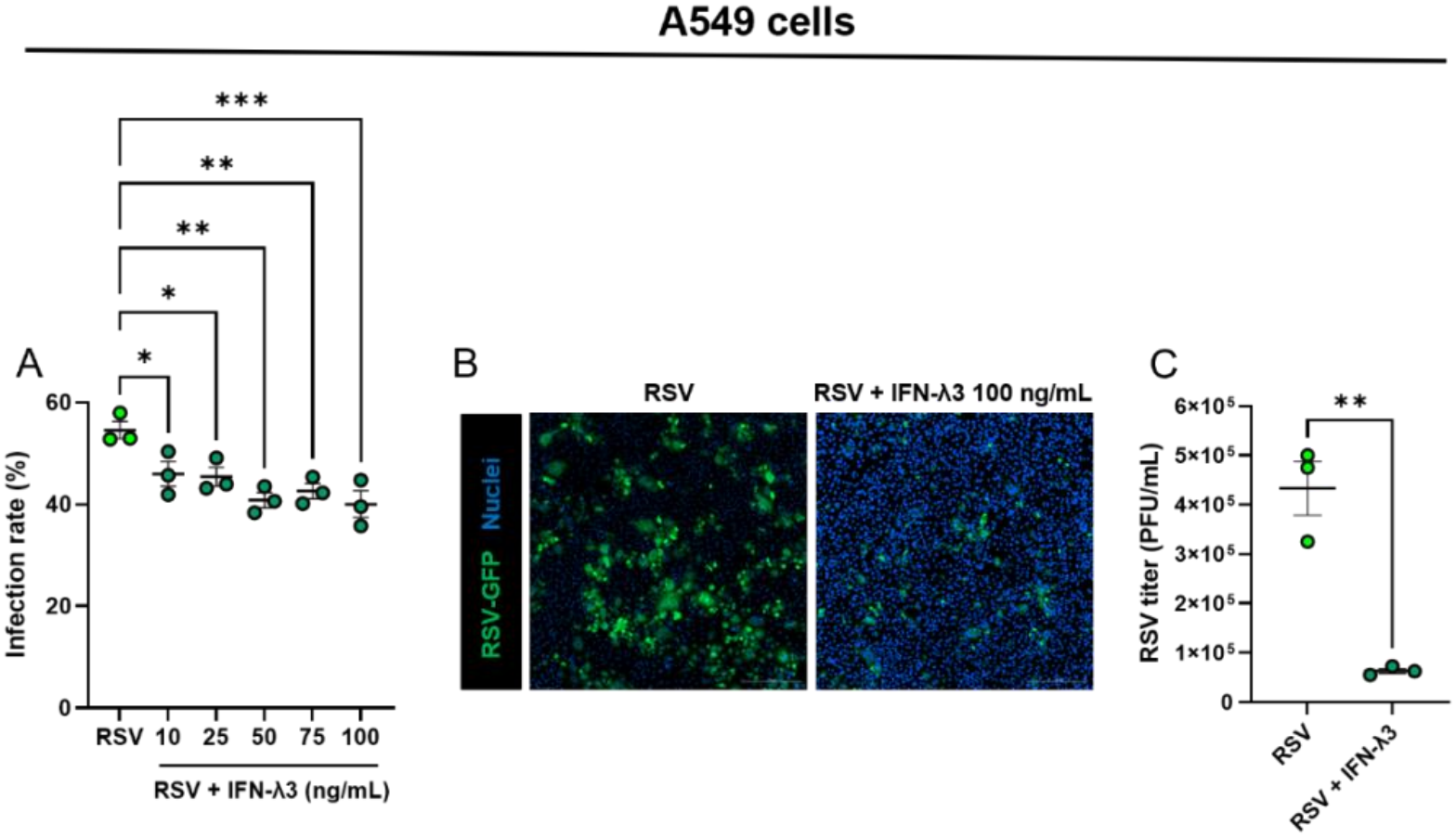
Prophylactic IFN-λ3 treatment reduces RSV infection rate and viral load in A549 cells. A549 cells (3×10^4^ per well) were seeded in 96-well plates overnight. **A)** Cells were treated with different concentrations of IFN-λ3 (10, 25, 50, 75, or 100 ng/mL) for 24 hours and infected with RSV-GFP (MOI 0.5) for 48 hours. Afterwards, cells were labeled with Hoechst 33342 (1 µg/mL), and GFP and Hoechst signals were detected by confocal fluorescence microscopy. Infection rate was calculated as the percentage of GFP^+^Hoechst^+^ / total Hoechst^+^. B) Cells were treated with IFN-λ3 (100 ng/mL) for 24 hours and infected with RSV-GFP (MOI 0.5). At 48 hpi, RSV-GFP titer was determined by plaque assay. Data are representative of two independent experiments performed in triplicates and expressed as mean ± SEM. Results were analyzed with unpaired t-test. *p<0.05, **p<0.01, ***p<0.001.

**Supplementary Figure 3.**
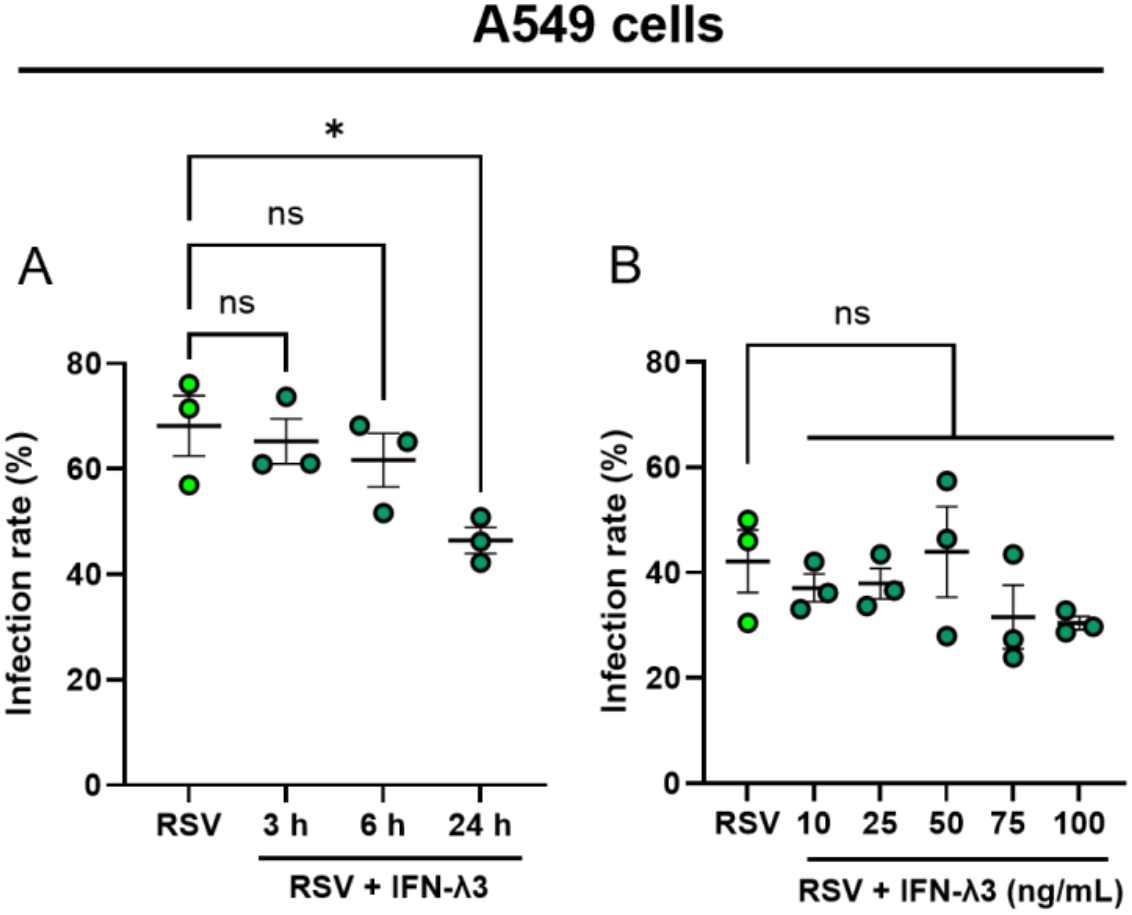
Timing of IFN-λ3 treatment is critical for protection against RSV infection. **A,B)** A549 cells (3×10^4^ per well) were seeded in 96-well plates overnight. **A)** Cells were treated with IFN-λ3 (100 ng/mL) and infected with RSV-GFP (MOI 0.5) at either 3, 6, or 24 hours post treatment. At 48 hpi, cells were labeled with Hoechst 33342 (1 µg/mL). **B)** Cells were infected with RSV-GFP (MOI 0.5) and were treated with different concentrations of IFN-λ3 (10, 25, 50, 75, or 100 ng/mL) at 24 hpi. At 48 hpi, cells were labeled with Hoechst 33342 (1 µg/mL). GFP and Hoechst signals were detected by fluorescence microscopy. Infection rate was calculated as the percentage of GFP^+^Hoechst^+^ / total Hoechst^+^. Data are representative of two independent experiments performed in triplicates and expressed as mean ± SEM. Results were analyzed using one-way ANOVA with Dunnett’s multiple comparisons test **(A)**, or Tukey’s multiple comparisons test **(B)**. *p<0.05, ns=not significant.

**Supplementary Figure 4.**
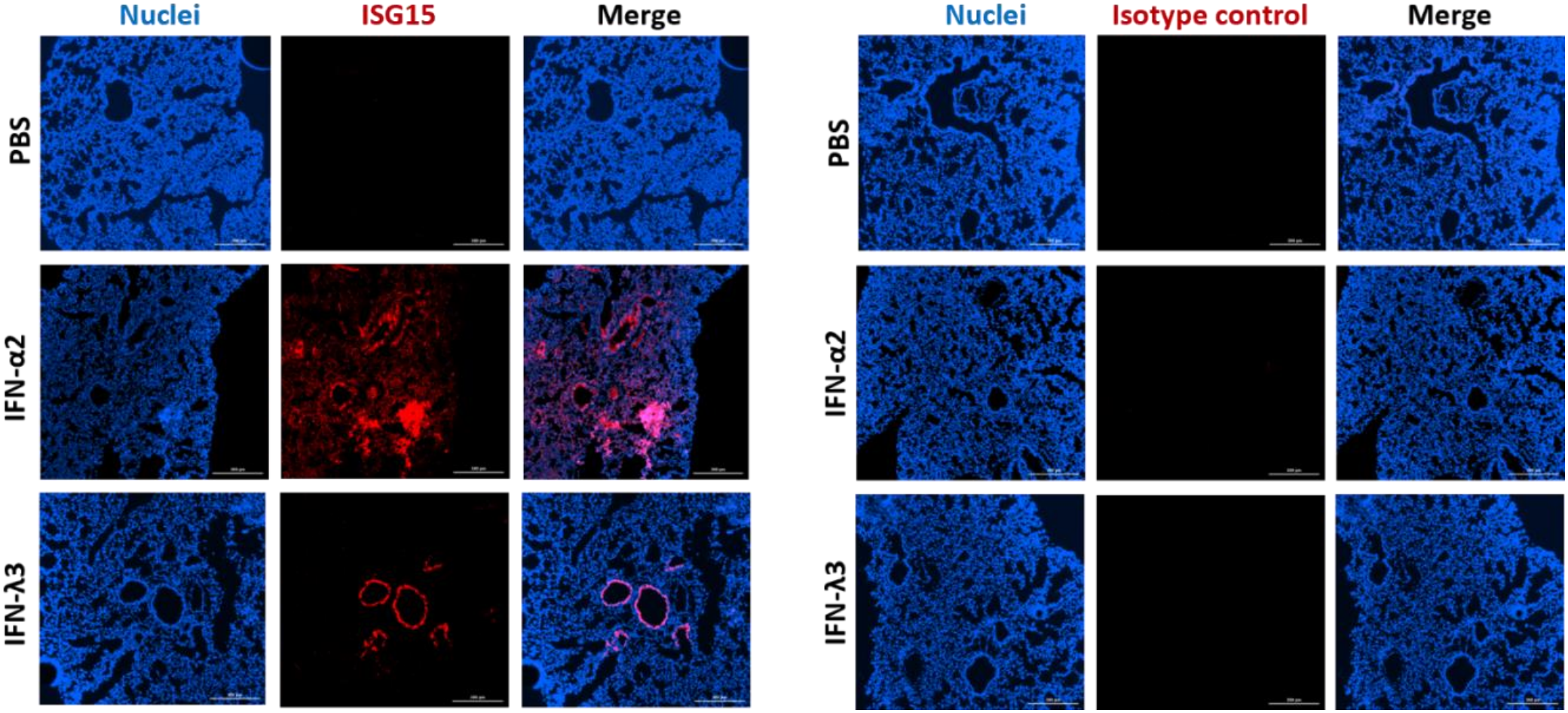
IFN-λ3 upregulates ISG15 expression in mouse airway epithelium. BALB/c mice were administered 50 µL of recombinant mouse IFN-λ3 (5 µg/animal), IFN-α2 (5 µg/animal) or PBS intranasally. Twenty-four hours later, left lungs were collected and processed as described in Materials and Methods. Representative immunofluorescence images of PBS-, IFN-λ3- or IFN-α2-treated mouse lung tissues stained for ISG15 (red) or matched rabbit IgG isotype control added at the same concentration as ISG15 and Hoechst 33342 (blue). Images were acquired using identical exposure and gain settings. Scale bar = 300 µm.

